# SgnC, a PATAN domain-containing response regulator, links polarity maintenance to Frz-dependent reversal control to regulate motility in *Myxococcus xanthus*

**DOI:** 10.64898/2026.12.14.773840

**Authors:** Ozan Ertekin, Timo Glatter, David Schaumann, Marco Herfurth, Maria Perez-Burgos, Lotte Søgaard-Andersen

## Abstract

Type IVa pilus (T4aP)-dependent motility and gliding in the rod-shaped cells of *Myxococcus xanthus* are coordinated by the polarity module that establishes leading/lagging cell polarity, thereby facilitating unidirectional motility, and the Frz chemosensory system, which triggers polarity inversions, and, thus, cellular reversals. How these systems are integrated is incompletely understood. The small GTPase MglA is the key regulator of motility and stimulates assembly of T4aP and Agl/Glt gliding complexes at the leading pole by interaction with downstream effectors. Here, we identify the PATAN domain-containing response regulator SgnC as a regulator of both motility systems. Lack of SgnC caused Frz-dependent hyper-reversals, whereas overexpression caused hypo-reversals. Proximity labelling and bacterial two-hybrid analyses placed SgnC in the MglA/SgmX/FrzS/SopA protein-protein interaction network for T4aP formation and identified a direct interaction with SgmX. SgnC localized to the leading pole in a SgmX-dependent manner. In turn, SgnC promoted polar localization of MglA and SgmX, consistent with interconnected MglA/SgmX/SgnC positive feedbacks at the leading pole. In addition, SgnC reduced the leading pole localization of phosphorylated FrzZ (FrzZ∼P), a Frz system output response regulator. Our findings support a model whereby SgnC acts at the interface between the polarity module and the Frz system and stabilizes leading/lagging polarity *via* two distinct mechanisms, i.e. stimulating MglA leading pole localization and inhibiting FrzZ∼P leading pole localization. We propose that this activity reduces the sensitivity of the polarity module to low, noisy Frz signaling, thereby stabilizing leading/lagging polarity and preventing inappropriate reversals.

**Importance:** The ability to maintain unidirectional translocation while retaining the ability to change direction is essential in the regulation of bacterial motility. In the rod-shaped *Myxococcus xanthus* cells, this regulation depends on the coordination of the polarity module, which establishes leading/lagging cell polarity, and the Frz chemosensory system, which triggers polarity inversions. We demonstrate that the response regulator SgnC links these systems. SgnC stimulates the leading pole localization of motility proteins while inhibiting the localization of the phosphorylated FrzZ response regulator. Consequently, SgnC inhibits inappropriate reversals and supports the maintenance of unidirectional translocation. Our findings suggest that SgnC contributes to a noise-reducing mechanism that prevents weak or fluctuating chemosensory signals from triggering inappropriate directional changes.

## Introduction

In bacteria, motility and its regulation are key to the colonization of various niches, interactions with host cells, virulence, biofilm formation, and fitness (1). For translocation on solid surfaces, bacteria commonly use type IVa pili (T4aP and less commonly gliding motility (1). T4aP are surface-exposed filamentous structures that are also important for adhesion to biotic and abiotic surfaces, biofilm formation, virulence, predation, protein secretion, DNA uptake, surface sensing, and phage infection (2). Key to this versatility is their ability to undergo cycles of extension, surface adhesion, and retraction, with retractions generating a force up to 150pN that is sufficient to pull a cell forward across a surface (3–6). The extension/adhesion/retraction cycles are powered by the highly conserved cell envelope-spanning T4aP machine (T4aPM) in which the cytoplasmic ATPases PilB and PilT stimulate the extension and retraction of T4aP, respectively (2). By contrast, the machineries that power gliding are less conserved and diverse bacteria have evolved distinct molecular machineries for gliding (1).

While the T4aPM is highly conserved, regulation of T4aP-dependent motility depends on lineage-specific proteins, which control the number and cellular localization of T4aP (7). For instance, in the rod-shaped *Pseudomonas aeruginosa* cells, the c-di-GMP-binding proteins FimW and FimX stimulate T4aP formation at one or both cell poles, respectively (8–14), while the Chp chemosensory system *via* its two output response regulators PilG and PilH regulates the polarity of unipolar T4aP (15, 16). In the spherical *Synechocystis* sp. PCC6803 (from hereon *Synechocystis*) cells, four PatA-like response regulators (PilG, PixG, PixE and LsiR), which have an N-terminal PATAN (for <u>PatA N</u>-terminus) domain (17) and a C-terminal receiver domain, together with their cognate upstream chemosensory system and/or photoreceptor regulate the number and localization of T4aP (18–23). Lastly, in the rod-shaped *Myxococcus xanthus* cells, the small Ras-like GTPase MglA is the key regulator of T4aP formation and stimulates the unipolar formation of T4aP, while the Frz chemosensory system with its two output response regulators FrzZ and FrzX regulates at which pole T4aP are formed (24, 25).

*M. xanthus* is a predatory soil bacterium with a social lifestyle (26). *M. xanthus* cells translocate across surfaces in the direction of their long axis with defined leading and lagging cell poles using two motility systems, one depends on T4aP and one depends on the Agl/Glt complexes for gliding (24, 25, 27). T4aP and the Agl/Glt complexes assemble at the leading pole and generate surface translocation in the same direction, thereby allowing the persistent unidirectional movement of a cell (28–30). The two motility systems are jointly regulated by MglA, which is inactive in its GDP-bound, active in its GTP-bound state, and localizes to one of the poles in the GTP-bound state where it stimulates the formation of T4aP and assembly of Agl/Glt complexes (29, 31–33). Consequently this pole becomes the leading pole. The nucleotide-bound state and localization of MglA is regulated by the remaining five proteins of the so-called polarity module. Specifically, the RomR/RomX complex acts as a guanine nucleotide exchange factor (GEF) and the MglB/RomY complex as a GTPase-activating protein (GAP) of MglA (31, 32, 34, 35). MglC is an adaptor protein that interacts with these two complexes (36, 37). These five proteins also localize asymmetrically to the cell poles resulting in high GEF activity at the leading pole and high GAP activity at the lagging pole, ultimately resulting in the localization of the active GTP-bound state of MglA to a single pole (31, 32, 34–36, 38). Leading/lagging polarity is dynamically regulated by the Frz system, and in response to Frz signaling, the leading/lagging polarity is inverted, akin to a spatial toggle switch. Specifically, Frz signaling results in phosphorylation of FrzZ (FrzZ∼P) and FrzX (FrzX∼P) that localize to the leading and lagging pole, respectively (39, 40) and act on the polarity module by unknown mechanisms to implement the switch in leading/lagging polarity of all six proteins of this module (31, 32, 34, 35, 41–44). Consequently, the pole at which T4aP and Agl/Glt complexes assemble is inverted and cells reverse their direction of movement (28, 30, 45).

At the leading pole, MglA directly interacts with effectors to stimulate the two motility systems. In the T4aP-dependent system, MglA directly recruits SgmX and FrzS (33, 46–49). MglA, SgmX and FrzS together with SopA make up a protein-protein interaction network that brings about the localization of PilB to the leading pole by an unknown mechanism and stimulate T4aP extension (33, 46–50) (See details below).

Here, we aimed to identify additional proteins involved in regulating T4aP-dependent motility in *M. xanthus*. To this end, we focused on PATAN domain-containing proteins because they are key regulators of T4aP-dependent motility in *Synechocystis*. Interestingly, detailed analysis of one of these proteins, the PatA-like response regulator SgnC, demonstrated that it not only regulates T4aP-dependent motility but also gliding. We demonstrate that SgnC functions at the interface of leading/lagging polarity maintenance by the polarity module and polarity inversion by the Frz system. We propose that SgnC is part of a noise-reducing mechanism to decrease the sensitivity of the polarity module to low, noisy Frz signaling, thereby preventing inappropriate reversals.

## Results

### Identification of PATAN domain-containing proteins with a MshEN_N domain in the α-clip insertion

Previous sequence-based analyses revealed that the *M. xanthus* genome encodes PATAN domain proteins (17). Using InterPro and pFAM, we identified 15 *M. xanthus* proteins with a PATAN domain (IPRO25497, PF14332) (Fig. 1A). Three of these proteins are composed only of a PATAN domain, while the remainder contains additional domains (Fig. 1A). Genes encoding PATAN domain-containing proteins are often in the vicinity of genes encoding MglA and MglB homologs (17, 51); however, none of the 15 PATAN proteins are encoded by genes close to the genes for MglA, two other genes encoding small Ras-like GTPases, MglB or the MglB paralog MglC (42, 51, 52). Of the 15 PATAN domain-containing proteins, four have previously been studied (Fig. 1A). SgnC (MXAN6627) and SgmC (MXAN1106) were suggested to stimulate T4aP-dependent motility (53). PglH (MXAN2050) was reported to be important for gliding and a correct reversal frequency (54). Finally, MXAN2807 was reported not to be important for motility (55).

**Fig. 1.**
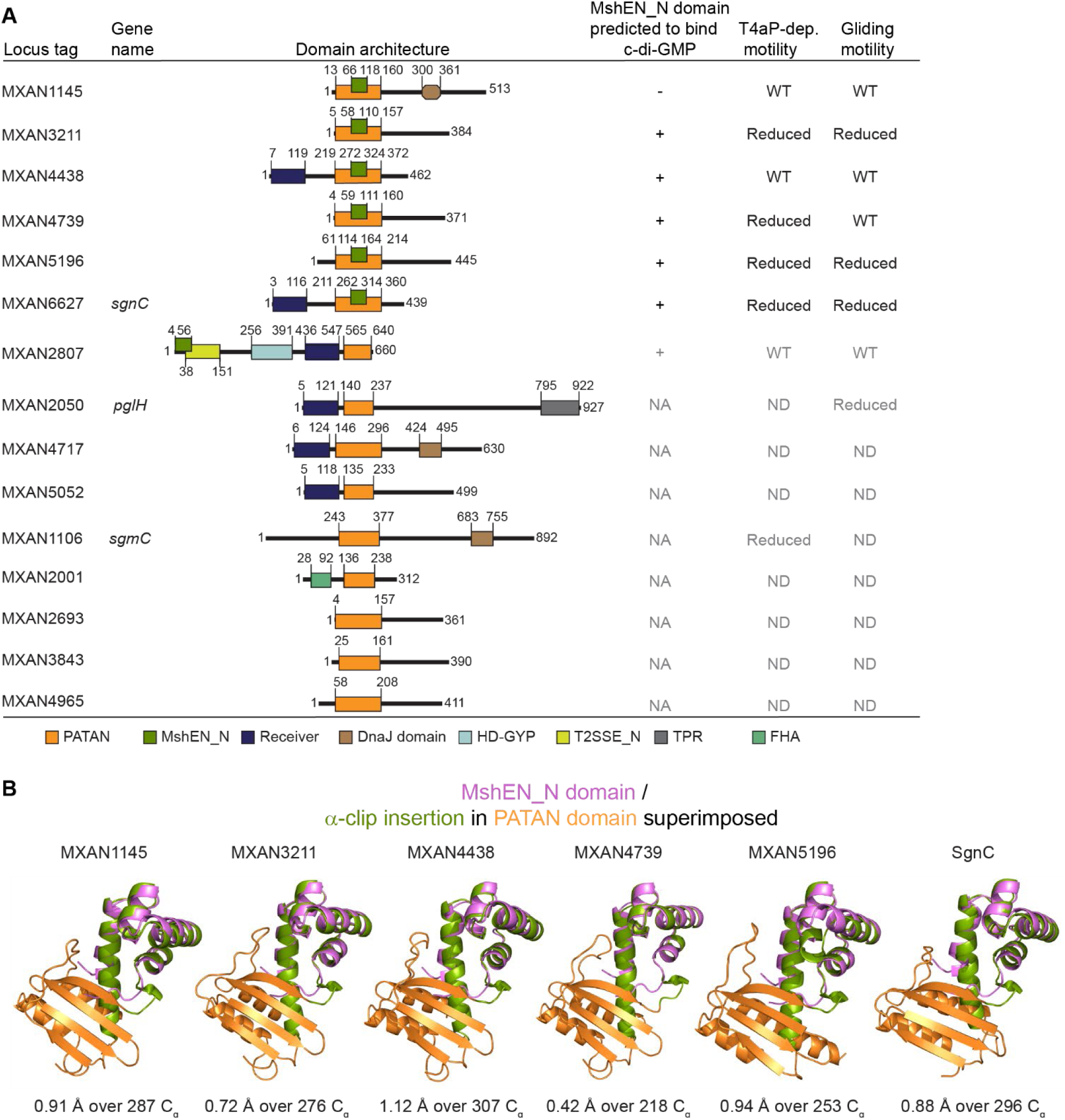
Analysis of *M. xanthus* proteins containing a PATAN domain. (A) Domain architecture of *M. xanthus* PATAN domain-containing proteins. Locus tags according to MXAN annotation of the *M. xanthus* genome together with names of genes described in the literature are listed. Proteins and domains are drawn to scale. See the legend below for the annotation of domains (TPR, tetratricopeptide repeat; FHA, forkhead-associated domain; HD-GYP, c-di-GMP phosphodiesterase). Predicted c-di-GMP binding by the MshEN_N domains is based on (56). Motility phenotypes of in-frame deletion mutants reported here are in black. Note that among the motility phenotypes presented here, genetic complementation experiments have only been done for *sgnC*. The relevance of MXAN2807 (55), PglH (54), and SgmC (53) in motility was previously reported. ND, not tested here or elsewhere. (B) Structural alignment of the α-clip insertions in the six *M. xanthus* PATAN domain-containing protein with a MshEN_N domain in the α-clip insertion with the solved structure of the MshEN_N domain of *V. cholerae* (56). The MshEN_N domain of *V. cholerae* is in purple, the α-clip insertions in green, and the PATAN domains in orange. The root mean square deviation (RMSD) of the structural alignment over the indicated C_α_ is indicated below for individual alignments. The PATAN domains of the *M. xanthus* proteins were excised from the AlphaFold2 models of the full-length proteins (Fig. S2).

The PATAN domain was originally identified in the PatA response regulator of *Anabaena* PCC 7120 and consists of four β-strands flanked by two α-helices and a so-called α-clip insertion domain between β3 and β4 (17) (Fig. S1A-B). The primary sequence and length of the α-clip insertions are not conserved (17). The α-clip insertions in the 15 *M. xanthus* PATAN domains also have little sequence similarity and vary in length (Fig. S1C). Interestingly, based on sequence analyses it was suggested that the α-clip insertion in six of the *M. xanthus* PATAN domains contains a MshEN_N domain (56). The MshEN domain was identified as a c-di-GMP binding domain in the N-terminus of the MshE ATPase, which stimulates the extension of the mannose-sensitive haemagglutinin type IV pilus in *Vibrio cholerae* (56–58). The MshEN domain can be divided into the MshEN_N and MshEN_C subdomains, with the MshEN_N domain being required and sufficient for c-di-GMP binding (56). Also, it was suggested that five of the six *M. xanthus* PATAN domains with a MshEN_N domain would be able to bind c-di-GMP (Fig. 1A; Fig. S1D) (56). To follow up on this suggestion, we generated Alphafold2 structural models of monomers of the six relevant full-length *M. xanthus* proteins. These models were of high confidence, except in regions predicted to be unstructured (Fig. S2AB). Importantly, the solved structure of the MshEN_N domain of MshE of *V. cholerae* (56) could readily be superimposed on part of the α-clip insertion in the six proteins (Fig. 1B). We also generated Alphafold2 structural models of the four full-length PatA-like response regulators of *Synechocystis*. These models were also of high confidence (Fig. S3AB). However, the solved structure of the MshEN_N domain could not be readily superimposed on the α-clip insertion in these four PATAN domains, which are also not predicted to have a MshEN_N domain based on their primary sequence, (Fig. S3C). We conclude that six of the 15 PATAN domain proteins in *M. xanthus* contain a MshEN_N domain in the α-clip insertion and five of these can potentially bind c-di-GMP (Fig. 1A). From here on, we focused on these six PATAN domain proteins.

### Four PATAN domain-containing proteins with a MshEN_N domain in the α-clip insertion are implicated in motility

To determine whether the six PATAN domain proteins with a MshEN_N domain in the α-clip insertion function in motility, we generated in-frame deletions in the corresponding genes and tested the mutants for motility in colony-based motility assays. On 0.5% agar, which is most favorable for T4aP-dependent motility (59), the wildtype (WT) *M. xanthus* strain DK1622 formed the long flares characteristic of T4aP-dependent motility, while the Δ*pilA* mutant, which lacks the major pilin of T4aP (60) did not. Among the six in-frame deletion mutants, the Δ*MXAN3211*, Δ*MXAN4739*, Δ*MXAN5196,* and Δ*sgnC* mutants had significantly reduced colony expansion and shorter flares compared to WT (Fig. 2A). On 1.5% agar, which is most favorable to gliding (59), WT displayed the characteristic single cells at the colony edge, whereas the Δ*aglQ* mutant, which lacks the motor of the Agl/Glt gliding complex (61, 62) did not. Among the six in-frame deletion mutants, the Δ*MXAN3211*, Δ*MXAN4739*, Δ*MXAN5196,* and Δ*sgnC* mutants had significantly reduced colony expansion compared to WT but still displayed single cells at the colony edge (Fig. 2A). These observations suggest that MXAN3211, MXAN4739, MXAN5196, and SgnC are important for both motility systems.

**Fig. 2.**
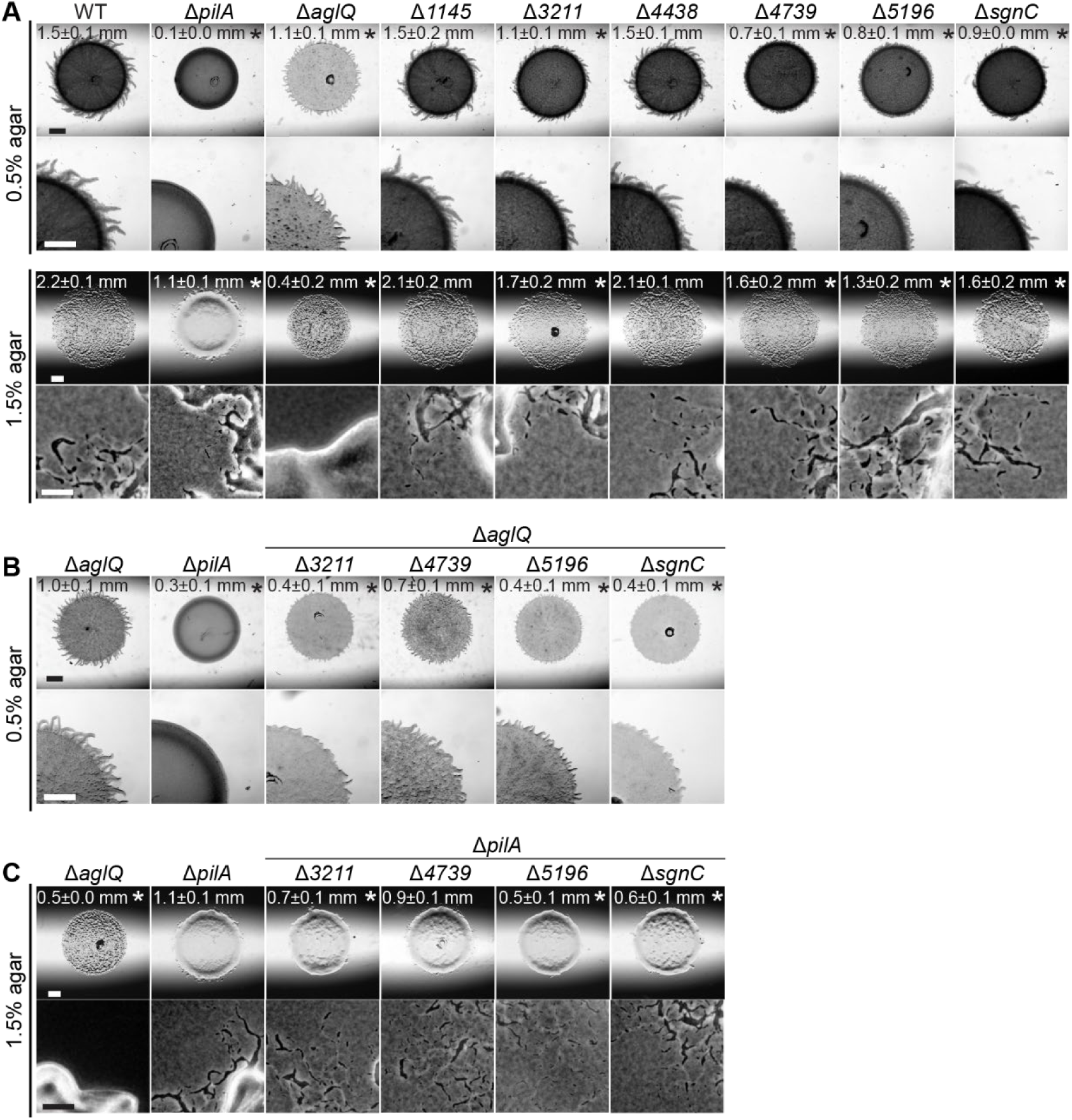
Colony-based motility assays of mutants lacking a PATAN domain-containing protein with a MshEN_N domain in the α-clip insertion (A) Colony-based assays for T4aP-dependent motility and gliding. T4aP-dependent motility and gliding were analyzed on 0.5% and 1.5% agar supplemented with 0.5% CTT broth, respectively. Numbers indicate the mean increase in colony radius ± standard deviation (STDEV) after 24 h (*n*=3 biological replicates). * *P*<0.05, two-tailed Student’s *t-*test for samples with equal variances compared to WT. Scale bars, 1 mm (images from 0.5% agar) and 1 mm and 50 µm (images from 1.5% agar upper and lower rows, respectively). (B) Colony-based assay for T4aP-dependent motility. Data presented as in (A) based on *n*=3 biological replicates. Scale bars, 1 mm. (C) Colony-based assays for gliding. Data presented as in (A) based on *n*=3 biological replicates. Scale bars, 1 mm (images in upper row) and 50µm (images in lower row). (A-C) The MXAN locus tags are shortened to the numbers of the corresponding genes for simplicity.

Because the Δ*aglQ* mutant, which can only move using T4aP, also exhibits significantly reduced flare formation on 0.5% agar (Fig. 2A), we compared flare formation and colony expansion of the Δ*aglQ* mutant to the Δ*MXAN3211*Δ*aglQ*, Δ*MXAN4739*Δ*aglQ*, Δ*MXAN5196*Δ*aglQ,* and Δ*sgnC*Δ*aglQ* double mutants on 0.5% agar. All four double mutants had significantly reduced colony expansion and shorter flares compared to the Δ*aglQ* mutant (Fig. 2B), suggesting that the lack of any of these four proteins causes a T4aP-dependent motility defect. Similarly, the Δ*pilA* mutant, which can only move by gliding motility, while still displaying single cells at the colony edge, also had significantly reduced colony expansion on 1.5% agar (Fig. 2A). Therefore, we compared its motility characteristics to those of the Δ*MXAN3211*Δ*pilA*, Δ*MXAN4739*Δ*pilA*, Δ*MXAN5196*Δ*pilA,* and Δ*sgnC*Δ*pilA* double mutants on 1.5% agar. We observed significantly reduced colony expansion in the Δ*MXAN3211*Δ*pilA*, Δ*MXAN5196*Δ*pilA,* and Δ*sgnC*Δ*pilA* double mutants compared to the Δ*pilA* mutant, while the Δ*4739*Δ*pilA* mutant had a colony expansion comparable to that of the Δ*pilA* mutant (Fig. 2C), suggesting that the lack of MXAN3211, MXAN5196 or SgnC causes a defect in gliding while lack of MXAN4739 does not. Altogether, these observations suggest that MXAN3211, MXAN5196, and SgnC are important for T4aP-dependent motility as well as for gliding, while MXAN4739 is important for T4aP-dependent motility only.

The three proteins (MXAN3211, MXAN5196, and SgnC) suggested to be important for both motility systems are predicted to bind c-di-GMP (Fig. 1A; Fig. S1D) (56). Moreover, among these three proteins, SgnC was suggested to be in close proximity to MglA in biotin-based proximity labeling experiments with MglA fused to the biotin ligase miniTurbo (MglA-mTurbo) (63). Therefore, from here on we focused on SgnC.

### SgnC inhibits cellular reversals in an Frz-dependent manner

SgnC is a response regulator with an N-terminal receiver domain in which the residues important for phosphorylation, including the potentially phosphorylatable Asp53 residue, are conserved (Fig. S1E). Previous RNAseq and Cappableseq experiments support that *sgnC* is not a part of an operon (Fig. 3A) (64). To resolve whether *sgnC* is indeed important for motility, we carried out genetic complementation experiments in which we ectopically expressed *sgnC-sfGFP* under the control of its promoter (P*_sgnC_*) on a plasmid integrated in a single copy at the Mx8 *attB* site in the Δ*sgnC* mutant (Fig. 3A). Colony-based motility assays on 0.5% and 1.5% agar revealed that the motility defects of the Δ*sgnC* mutant were fully corrected in the complementation strain (Fig. 3A). Additionally, we found that the SgnC-sfGFP fusion was fully functional when expressed form the native locus (Fig. 3A).

**Fig 3.**
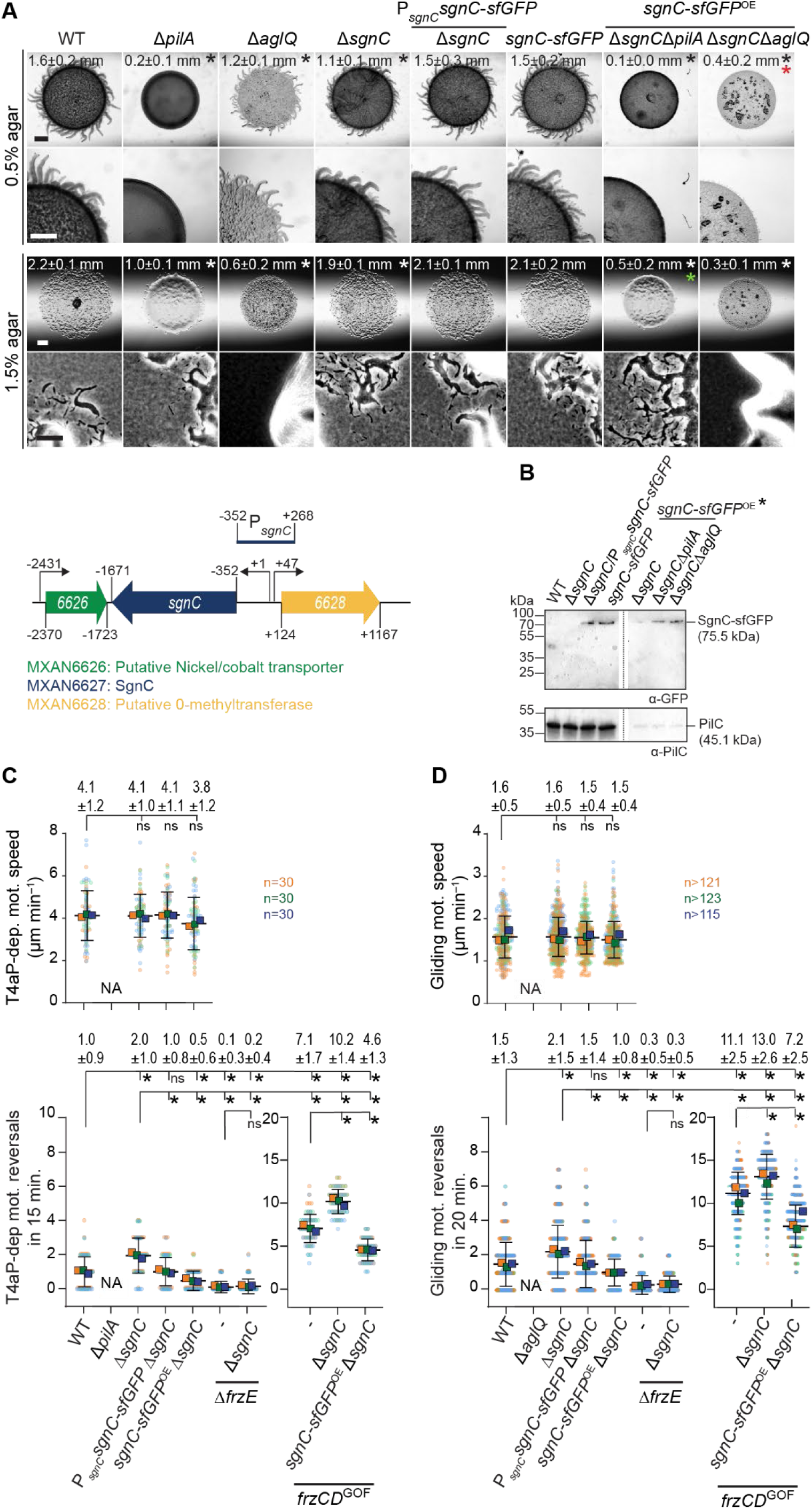
SgnC inhibits reversals in a Frz-dependent manner. (A) SgnC is important for T4aP-dependent motility and gliding in colony-based assays. The assays were done and analyzed as in Fig. 2A based on *n*=3 biological replicates. * *P*<0.05, two-tailed Student’s *t-*test for samples with equal variances compared to WT (black and white), the Δ*aglQ* mutant (red), and the Δ*pilA* mutant (green), respectively. Scale bars, 1 mm (images from 0.5% agar) and 1 mm and 50µm (images from 1.5% agar upper and lower rows, respectively). Bottom, *sgnC* locus drawn to scale. Kinked arrows indicate transcriptional start sites with +1 as the transcriptional start site of *sgnC* (64). Numbers in black indicate the first and last nucleotide in start and stop codons, respectively relative to +1. The blue bar labeled P*_sgnC_* indicates the 620 bp fragment upstream of the *sgnC* start codon used for ectopic expression of *sgnC*. (B) Determination of SgnC-sfGFP abundance by immunoblotting. Protein from total cell extracts of 10^8^ cells from exponentially growing suspension cultures of the indicated strains was separated by SDS-PAGE and probed with α-GFP antibodies (top) and after stripping with α-PilC antibodies as a loading control (bottom). For the strains marked with *, samples were diluted 1:50 before loading. All samples were separated on the same SDS-PAGE gel and analyzed on the same blot; the gap between lanes indicates lanes deleted for presentation purposes. (C, D) SgnC inhibits Frz-dependent reversals. T4aP-dependent motility was measured for single cells on a polystyrene surface covered with 1% methylcellulose (C) and gliding on 1.5% agar supplemented with 0.5% CTT broth (D). Individual data points from *n*=3 biological replicates indicated in three different colors and with the number of cells per replicate indicated in the corresponding colors. The mean is shown for each experiment, and the mean ± STDEV based on all experiments is shown on top. * *P* < 0.05 and ns, not significant using the One-Way ANOVA multiple comparison test with the Dunnett’s *post hoc* test for speed and reversal distributions. NA, not applicable because cells are non-motile under the chosen conditions.

To determine whether overexpression of SgnC affects motility, we expressed *sgnC-sfGFP* under the control of the strong *pilA* promoter from the Mx8 *attB* site in the Δ*sgnC* mutant (from here on referred to as *sgnC-sfGFP*^OE^ for <u>o</u>ver<u>e</u>xpression). As assessed by immunoblotting, SgnC-sfGFP abundance was ∼50-fold higher in the SgnC-sfGFP^OE^ strain compared to SgnC-sfGFP expressed from the native locus (Fig. 3B). Colony-based motility assays on 0.5% and 1.5% agar revealed that SgnC-sfGFP^OE^ in the Δ*sgnC*Δ*aglQ* and Δ*sgnC*Δ*pilA* genetic backgrounds caused significantly reduced colony expansion compared to the Δ*aglQ* or Δ*pilA* mutants, respectively (Fig. 3A). We conclude that not only the absence of SgnC but also an increased abundance of SgnC result in motility defects.

Motility defects observed in the colony-based assays can be caused by *bona fide* motility defects or an altered reversal frequency. To discriminate between these two possibilities, we determined the speed and reversal frequency of single cells moving either by T4aP-dependent motility in 1% methylcellulose or by gliding on 1.5% agar. Under both conditions, the Δ*sgnC* cells moved with a speed similar to that of WT (Fig. 3C, D); however, they reversed significantly more frequently than WT, and this hyper-reversal phenotype was complemented by the ectopic expression of *sgnC-sfGFP* under the control of P*_sgnC_* (Fig. 3C, D). Conversely, the SgnC-sfGFP^OE^ cells had a reversal frequency that was significantly lower than WT under both conditions and again without a change in speed (Fig. 3C, D). These results demonstrate that SgnC inhibits cellular reversals without causing direct motility defects.

To determine whether SgnC inhibits Frz-dependent reversals, we performed genetic epistasis experiments. First, we introduced the Δ*sgnC* mutation into cells lacking the FrzE kinase (Δ*frzE*), which is essential for Frz-dependent reversals and phosphorylates FrzZ and FrzX (40, 65, 66). The Δ*frzE* mutant as expected hypo-reversed under both conditions (Fig. 3C, D). The Δ*frzE*Δ*sgnC* mutant hypo-reversed similarly to the Δ*frzE* mutant (Fig. 3C, D), demonstrating that the hyper-reversal phenotype observed in the Δ*sgnC* mutant depends on the Frz-system. Next, we took advantage of an N-terminal truncation of the cytoplasmic chemoreceptor FrzCD lacking residues 6-130 (from here on referred to as FrzCD^GOF^, for <u>g</u>ain-<u>o</u>f-function), which causes constitutive Frz signaling resulting in a hyper-reversal phenotype under both conditions (Fig. 3C, D) (65). The *frzCD*^GOF^Δ*sgnC* double mutant had a significantly higher reversal frequency than the *frzCD*^GOF^ mutant under both conditions (Fig. 3C, D). Conversely, overexpression of SgnC-sfGFP in the *frzCD*^GOF^ genetic background caused a significantly lower reversal frequency than the *frzCD*^GOF^ mutant under both conditions (Fig. 3C, D). Based on these single-cell analyses, we conclude that SgnC inhibits cellular reversals in a Frz-dependent manner.

### SgnC binds c-di-GMP with low affinity *in vitro* and this binding is not important for SgnC function

The MshEN_N domain in SgnC is predicted to bind c-di-GMP (56) (Fig. 1A, Fig. S1D). To examine whether SgnC binds c-di-GMP, we purified full-length SgnC fused to a His_6_-MalE tag (His_6_-MalE-SgnC) and a c-di-GMP non-binding variant with the G264I substitution (His_6_-MalE-SgnC^G264I^, which abolishes c-di-GMP binding by the MshEN_N domain (56, 67) (Fig. S1D; S4A). In size exclusion chromatography, both variants eluted at volumes estimated to correspond to dimers of a globular protein (Fig. S4B). In Bio-Layer interferometry-based assays, His_6_-MalE-SgnC bound c-di-GMP with a K_D_ of >40 µM, while His_6_-MalE-SgnC^G264I^ did not detectably bind c-di-GMP (Fig. S4C-D).

To examine whether c-di-GMP binding is important for SgnC function *in vivo*, we ectopically expressed SgnC-sfGFP and SgnC^G264I^-sfGFP from the Mx8 *attB* site under the control of P*_sgnC_* in the Δ*sgnC* mutant. The two proteins accumulated at similar levels (Fig. S4E) and both restored the motility defects of the Δ*sgnC* mutant (Fig. S4F). We conclude that SgnC binds c-di-GMP with a low affinity *in vitro via* its MshEN_N domain; however, this binding is not important for its function in motility under the conditions tested.

### SgnC is in close proximity to MglA effectors for T4aP-dependent motility and interacts directly with SgmX

We speculated that SgnC could function by interacting with other proteins. To identify potential interaction partner(s) of SgnC, we used two approaches. Firstly, previously it was shown that proteins that directly interact can mutually stabilize each other in *M. xanthus* (68–73). Therefore, to identify potential SgnC interaction partner(s), we used whole-cell label-free quantitative mass spectrometry (LFQ-MS) -based proteomics to determine protein abundance relative to WT in the Δ*sgnC* and *sgnC-sfGFP*^OE^ mutants grown on 1.5% agar supplemented with 1% CTT broth. Using total protein from four biological replicates of each strain we detected 4629, 4627, and 4628 proteins in WT, the Δ*sgnC* mutant, and the *sgnC-sfGFP*^OE^ mutant, respectively. Using a Log_2_ (fold change (FC)) of ≥2.0 (4.0-fold increase) or ≤-2.0 (4.0-fold decrease) in protein abundance, and a -Log_10_ (*P*-value) ≥2.0 (*P*-value ≤0.01) as criteria for significant changes, lack of SgnC and SgnC-sfGFP^OE^ resulted in altered abundance of only three proteins and four proteins, respectively (Fig. S5). None of these proteins have previously been associated with motility and/or its regulation, suggesting that neither lack nor overexpression of SgnC alter the accumulation of proteins important for motility and/or its regulation.

In the second approach to identify SgnC interaction partners, we performed proximity labeling experiments. To this end, we separately fused SgnC and sfGFP to the promiscuous biotin ligase mTurbo tagged with a FLAG-tag (mTurboFLAG). Subsequently, we generated two strains in which *sgnC-mTurboFLAG* was expressed from either the native locus or the Mx8 *attB* site under the control of the strong *pilA* promoter (*sgnC-mTurboFLAG*^OE^) to mimic high accumulation levels of SgnC. SgnC-mTurboFLAG accumulated in both strains and complemented the Δ*sgnC* mutant when expressed from the native site (Fig. S6A-C), demonstrating that the fusion is active. As a control, we expressed *sfGFP-mTurboFLAG* from the vanillate inducible promoter (P_van_), and the vanillate concentration was adjusted to achieve an accumulation level of sfGFP-mTurboFLAG similar to that of SgnC-mTurboFLAG in the two *sgnC-mTurboFLAG* strains (Fig. S6A). For the proximity labeling experiments, cells were grown on a plastic surface covered with 1% CTT broth and supplemented with biotin for four h (For details, see Materials and Methods).

Using a Log_2_(FC) of ≥1.0 (2.0-fold increase) in protein enrichment, and a -Log_10_ (*P*-value) ≥2.0 (*P*-value ≤0.01) as criteria for significant enrichment, we detected ten significantly enriched proteins including SgnC, when SgnC-mTurboFLAG was expressed from the native locus (Fig. 4A; Table S1). Interestingly, four of these proteins are connected to T4aP-dependent motility, i.e. three (SgmX, FrzS, and SopA) are important for the extension of T4aP and one (PilT5) is a paralog of the primary retraction ATPase PilT (6). The remaining five proteins have not been associated with motility or its regulation. In the SgnC-mTurboFLAG^OE^ strain, 70 proteins including SgnC and eight other proteins previously implicated in motility were enriched (Fig. 4A; Table S1). These eight proteins also included SgmX, FrzS, and SopA; moreover, the extension ATPase PilB but not PilT5 was enriched. In addition, the bactofilin BacP, which by an unknown mechanism is important for T4aP-dependent motility (52), was enriched. Similarly, the histidine protein kinase DifE, which is important for the synthesis of the polysaccharide EPS that stimulates T4aP-dependent motility (74, 75), was enriched. AglZ, which interacts with MglA, is essential for gliding, and stimulates the assembly of the Agl/Glt complex (29, 47, 76), was also enriched. Finally, MglB, the MglA GAP (31, 32), was enriched. The remaining 61 enriched proteins have not been implicated in motility. These results were surprising because SgmX, FrzS, SopA, PilB, PilT5, BacP, and AglZ have not been implicated in regulation of the reversal frequency, while lack of MglB causes a hyper-reversal phenotype but those reversals are Frz-independent (31, 32), and the role of DifE and EPS in the regulation of the reversal frequency is controversial with lack of EPS being reported to cause either an increased or a decreased reversal frequency (77–79).

**Fig. 4.**
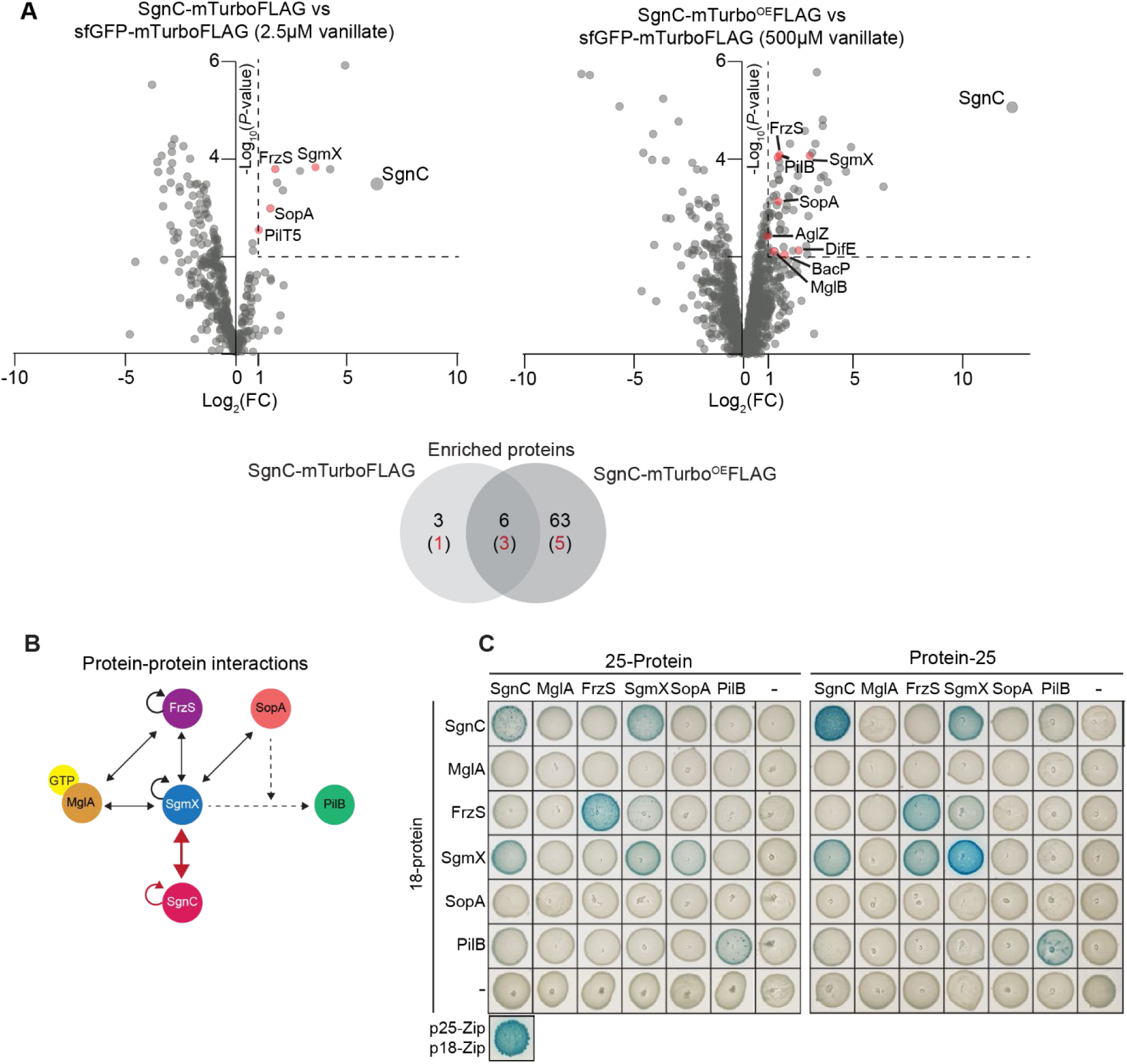
SgnC is in close proximity to MglA effectors for T4aP-dependent motility and directly interacts with SgmX. (A) Volcano plots showing the enrichment of proteins in the proximity labeling experiment with SgnC-mTurboFLAG and sfGFP-mTurboFLAG. *sgnC-mTurboFLAG* was expressed from the native locus (left panel) or overexpressed (SgnC-mTurboFLAG^OE^) (right panel). *sfGFP-mTurboFLAG* was expressed under the control of P_van_ from a plasmid integrated in a single copy at the *18-19* intergenic locus. Vanillate was added to final concentrations of 2.5µM and 500µM to equal the levels of sfGFP-mTurboFLAG to that of SgnC-mTurboFLAG. X-axis, log_2_ (FC) of mean protein intensities in SgnC-mTurboFLAG samples relative to the sfGFP-mTurboFLAG samples. Y-axis, −Log_10_ (*P*-value). Significantly enriched proteins fulfill the criteria log_2_ (FC) ≥1.0 and −log_10_ *P*-value ≥2.0, and are listed in Table S1. Significance thresholds are indicated with dashed lines. SgnC is indicated by a big gray dot and proteins associated with motility in red. Data points represent the means of *n*=4 biological replicates. Below, Venn diagram of the number of significantly enriched proteins under the two conditions; numbers in red indicate proteins associated with motility. (B) Summary of protein-protein interactions involving MglA, FrzS, SgmX, SopA, PilB, and SgnC. Black arrows, previously shown interactions; red arrows, the interactions involving SgnC detected in (C). The dashed arrows indicate that SgmX by an unknown mechanism stimulates the polar localization of PilB and that SopA by an unknown mechanism stimulates this activity. (C) BACTH assay for MglA, FrzS, SgmX, SopA, PilB and SgnC interactions. Full-length proteins were fused to the N- and C-terminus of T25 and the C-terminus of T18. Empty plasmids encoding T18 or T25 were used as negative controls. Lower left corner, T25-Zip + T18 Zip positive control.

To follow up on these results and focus on T4aP-dependent motility, we concentrated on MglA together with SgmX, FrzS, SopA, and PilB for three reasons. First, SgmX, FrzS, and SopA were enriched not only at native SgnC levels but also when SgnC was overexpressed. Second, MglA was suggested to be in close proximity to SgnC in MglA-mTurbo-based proximity labeling experiments (63). Third, MglA, SgmX, FrzS, and SopA make up a protein-protein interaction network at the leading pole that brings about the polar localization of PilB, stimulates T4aP extension and T4aP-dependent motility (33, 46–49, 80) (Fig. 4B). In this network, MglA interacts directly with SgmX and FrzS. Moreover, FrzS directly interacts with SgmX, thereby further stimulating SgmX polar localization (48, 49). SopA is jointly recruited to the leading cell pole by FrzS and SgmX, but has only been shown to directly interact with SgmX (48). In this interaction network, MglA and SgmX are essential for T4aP formation and T4aP-dependent motility, while FrzS and SopA contribute to but are not essential for these two processes (33, 46, 48, 81). Therefore, it was suggested that MglA/SgmX constitute the main pathway for T4aP formation and that FrzS and SopA stimulate the MglA/SgmX pathway (48). However, a direct interaction between SgmX (or FrzS and SopA) and PilB has not been detected.

To test whether SgnC could be part of the MglA/SgmX/FrzS/SopA/PilB interaction network, we used bacterial adenylate cyclase two-hybrid (BACTH) assays to test for direct interactions with full-length MglA, SgmX, FrzS, SopA, PilB, and SgnC fused to the T18 and T25 fragments of *Bordetella pertussis* CyaA (Fig. 4C). FrzS, SgmX, and PilB self-interacted in the BACTH assay, in agreement with the observations that FrzS (81) and SgmX (33) are likely dimeric, and PilB is hexameric (82, 83). Moreover, we confirmed that SgmX interacts with FrzS and SopA (48, 49). Although MglA directly interacts with FrzS and SgmX *in vitro* (33, 46, 47, 49), we did not observe an interaction between these proteins. Furthermore, we observed that SgnC self-interacted, in agreement with His_6_-MalE-SgnC possibly purifying as a dimer (Fig. S4B). Strikingly, we also observed an interaction between SgnC and SgmX, but not with MglA, FrzS, SopA, or PilB. These observations support that SgnC is part of the MglA/FrzS/SgmX/SopA protein-protein interaction network (Fig. 4B).

### SgnC localizes dynamically to the leading cell pole in an SgmX-dependent manner

Because MglA, SgmX, FrzS, SopA and PilB localize to the leading pole, we hypothesized that SgnC is also polarly localized. Using the functional SgnC-sfGFP fusion expressed from the native site (Fig. 3A-B), we observed that on average 83% of cells had at least one polar SgnC-sfGFP cluster, and SgnC-sfGFP predominantly localized in a single cluster at the leading pole (58% of cells) (Fig. 5A-B); and, this polar localization switched to the new leading pole during a reversal (Fig. 5A-B). In the hypo-reversing SgnC-sfGFP^OE^ cells, in which SgnC-sfGFP abundance is ∼50-fold higher than when SgnC-sfGFP is synthesized from the native locus (Fig. 3B), SgnC-sfGFP also mostly localized unipolarly at the leading pole (Fig. 5A-B). Of note, the percentage of polarly localized SgnC-sfGFP in the hyporeversing SgnC-sfGFP^OE^ cells was as in the SgnC-sfGFP cells, but because there is ∼50-fold more SgnC-sfGFP in these cells, the amount of protein at the leading pole is highly increased.

**Fig. 5.**
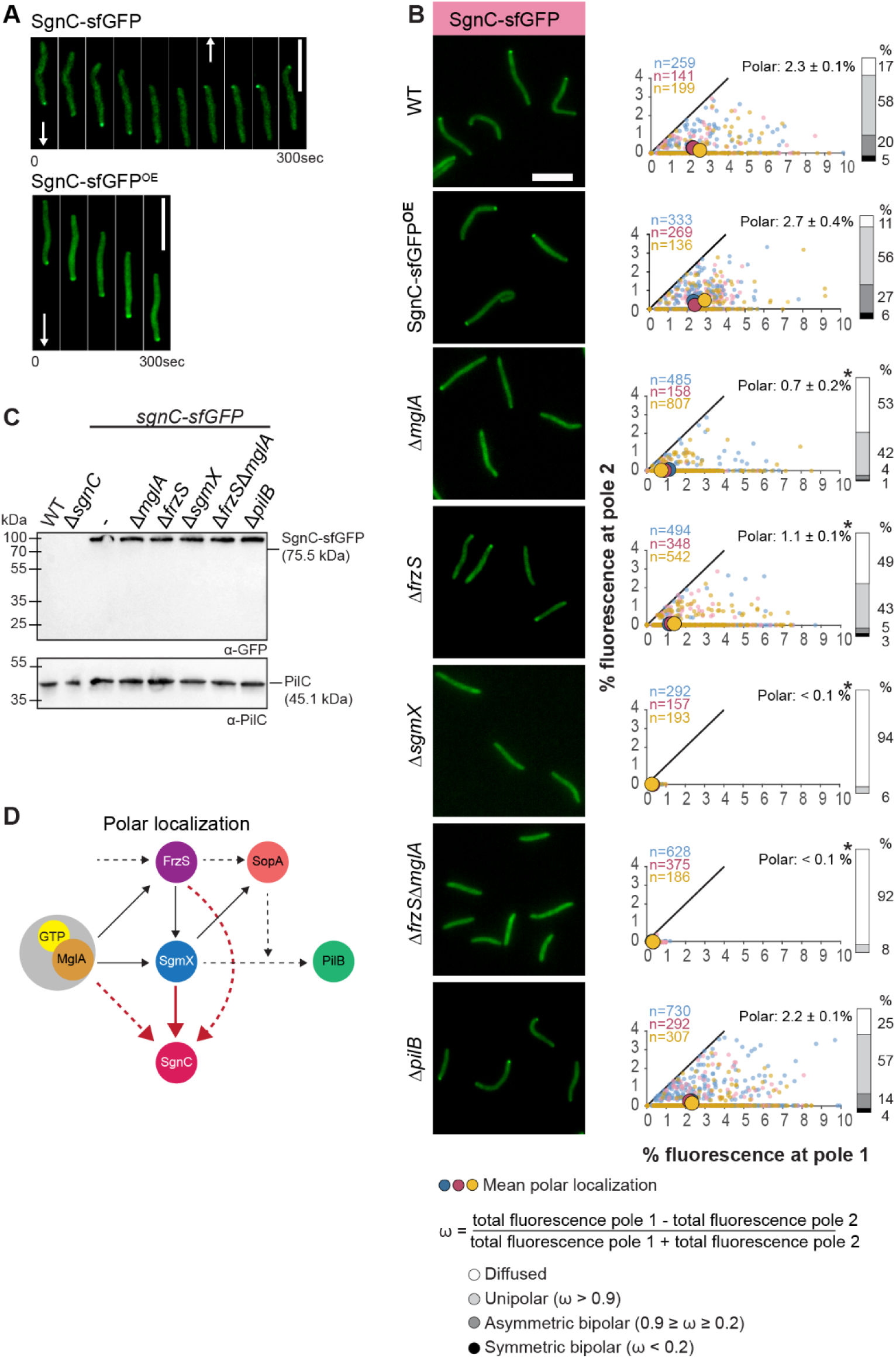
SgnC localizes dynamically to the leading cell pole and SgmX is essential for its localization. (A) SgnC-sfGFP localizes dynamically with a large cluster at the leading cell pole. Cells were imaged by time-lapse fluorescence microscopy every 30 sec (upper) or 60 sec (lower). Scale bar, 5 µm. (B) Quantification of the polar localization of SgnC-sfGFP. On the left, a representative image of each strain. Scale bars, 5µm. In the scatter plots, the percentage of total fluorescence at pole 2 is plotted against the percentage of total fluorescence at pole 1 for all cells. Pole 1 is per definition the pole with the highest fluorescence. Individual data points and the mean polar localization pattern from *n*=3 biological replicates are shown in three different colors, the number of cells per replicate is indicated in the corresponding colors. Numbers in the upper right corners indicate the mean percentage of total polar fluorescence based on all three experiments including cells without clusters. Black lines are symmetry lines. For all cells with cluster(s), an asymmetry index, ω, was calculated and localization patterns binned into three categories as indicated; diffuse localization was determined when no polar signal was detected. Bar diagrams indicate the percentage of cells with a polar localization pattern and diffuse localization according to the color code. *, *P*<0.05, two-tailed Student’s t-test for samples with equal variances compared to otherwise WT cells for mean percentage of total polar fluorescence. (C) Immunoblot to assess the abundance of SgnC-sfGFP in different mutants. Protein from total cell extracts of 10^8^ cells from exponentially growing suspension cultures of the indicated strains was separated by SDS-PAGE and probed with α-GFP antibodies (top) and after stripping with α-PilC antibodies as a loading control (bottom). (D) Summary of interactions involved in the polar localization of SgnC. Black arrows indicate previously shown polar localization interactions based on direct protein-protein interactions and black dashed arrows previously shown interactions by unknown mechanisms including the MglA-independent polar localization of FrzS. The gray circle surrounding MglA-GTP indicates the polar recruitment of MglA-GTP by the RomR/RomX complex of the polarity module. The red arrow indicates polar recruitment of SgnC by direct interaction with SgmX; the dashed red arrows indicate an indirect effect of MglA and FrzS *via* SgmX.

Next, we asked how SgnC is recruited to the leading cell pole. Because SopA only has a minor role in stimulating T4aP extension and T4aP-dependent motility (48), we focused on MglA, FrzS, SgmX, and PilB. In the absence of any one of these proteins, SgnC-sfGFP abundance was at the same level as in WT (Fig. 5C). In the Δ*mglA* mutant, the mean polar signal of SgnC-sfGFP was significantly reduced from 2.3% to 0.7% (∼70% reduction) and the percentage of cells with at least one polar cluster was reduced to 47% (Fig. 5B). In the Δ*frzS* mutant, the mean polar SgnC-sfGFP signal was significantly reduced to 1.1% (∼52% reduction) and the percentage of cells with at least one polar cluster was reduced to 51% (Fig. 5B). Strikingly, in the Δ*sgmX* mutant, the polar SgnC-sfGFP signal was essentially lost, i.e. the mean polar signal was <0.1%, and the percentage of cells with at least one polar cluster was reduced to 6% (Fig. 5B).

Because MglA and FrzS are important for the polar localization of SgmX (33, 46, 48, 49) and the BACTH assays demonstrated that SgnC interacts with SgmX, while not interactions with MglA and FrzS were detected, we hypothesized that the effect of MglA and FrzS on SgnC-sfGFP polar localization would be indirect through a reduction in SgmX polar localization. Indeed, in the Δ*frzS*Δ*mglA* double mutant, in which SgmX still accumulates but is no longer polarly localized (48, 49), SgnC-sfGFP polar localization was essentially abolished (Fig. 5B, C). Finally, in the absence of PilB, SgnC-sfGFP polar localization was not significantly changed (Fig. 5B). Altogether, these findings suggest that SgmX by direct interaction recruits SgnC to the leading pole, and that the effects of MglA and FrzS are indirect (Fig. 5D).

### SgnC stimulates the polar localization of MglA, SgmX, and PilB at the leading cell pole

To determine whether SgnC affects polar localization of MglA, SgmX, FrzS, and/or PilB, we determined their localization in Δ*sgnC* cells as well as in cells overexpressing SgnC. To verify the overexpression of SgnC, we expressed *sgnC-FLAG* ectopically under the control of the strong *pilA* promoter (SgnC-FLAG^OE^). SgnC-FLAG was fully functional (Fig. S7A), and accumulated at a ∼50-fold higher level in the SgnC-FLAG^OE^ strain (Fig. S7B). We used previously characterized fusion proteins all of which were expressed from their native loci, i.e. partially active MglA-mVenus (34) and PilB-mCherry (48), as well as fully active SgmX-mVenus (33) and FrzS-GFP (80). The abundance of the four fusion proteins in Δ*sgnC* and SgnC-FLAG^OE^ cells were comparable to those in WT (Fig. S8C).

In agreement with previous reports (31, 32), MglA-mVenus localized mostly unipolarly (41%) or in a bipolar, asymmetric pattern (46%) in WT (Fig. 6A). In Δ*sgnC* cells this pattern was similar, however, the mean polar signal was significantly decreased from 5.4% to 4.5% (∼17% reduction) (Fig. 6A). For SgmX-mVenus, we confirmed that it localizes unipolarly in WT (33, 46) (Fig. 6B). This pattern was not altered in the Δ*sgnC* mutant, however, the mean polar signal was significantly decreased from 37.1% to 27.9% (∼25% reduction) (Fig. 6B). For FrzS-GFP, we confirmed that it localized predominantly unipolarly (50%) or in a bipolar, asymmetric pattern (49%) in WT (80), and this pattern and the mean polar signal were not significantly changed in the Δ*sgnC* mutant (Fig. 6C). For PilB-mCherry, we confirmed (50) that it was predominantly unipolar in otherwise WT (79%) (Fig. 6D). In the Δ*sgnC* mutant, the mean polar fluorescence was significantly decreased from 3.6% to 1.0% (∼72% reduction) and the percentage of cells with a unipolar PilB-mCherry cluster was decreased to 45% (Fig. 6D). Thus, the polar localization of MglA-mVenus, SgmX-mVenus, and PilB-mCherry but not FrzS-GFP was decreased in the Δ*sgnC* mutant, supporting that SgnC stimulates polar localization of these three proteins at the leading pole (Fig. 6E).

**Fig. 6.**
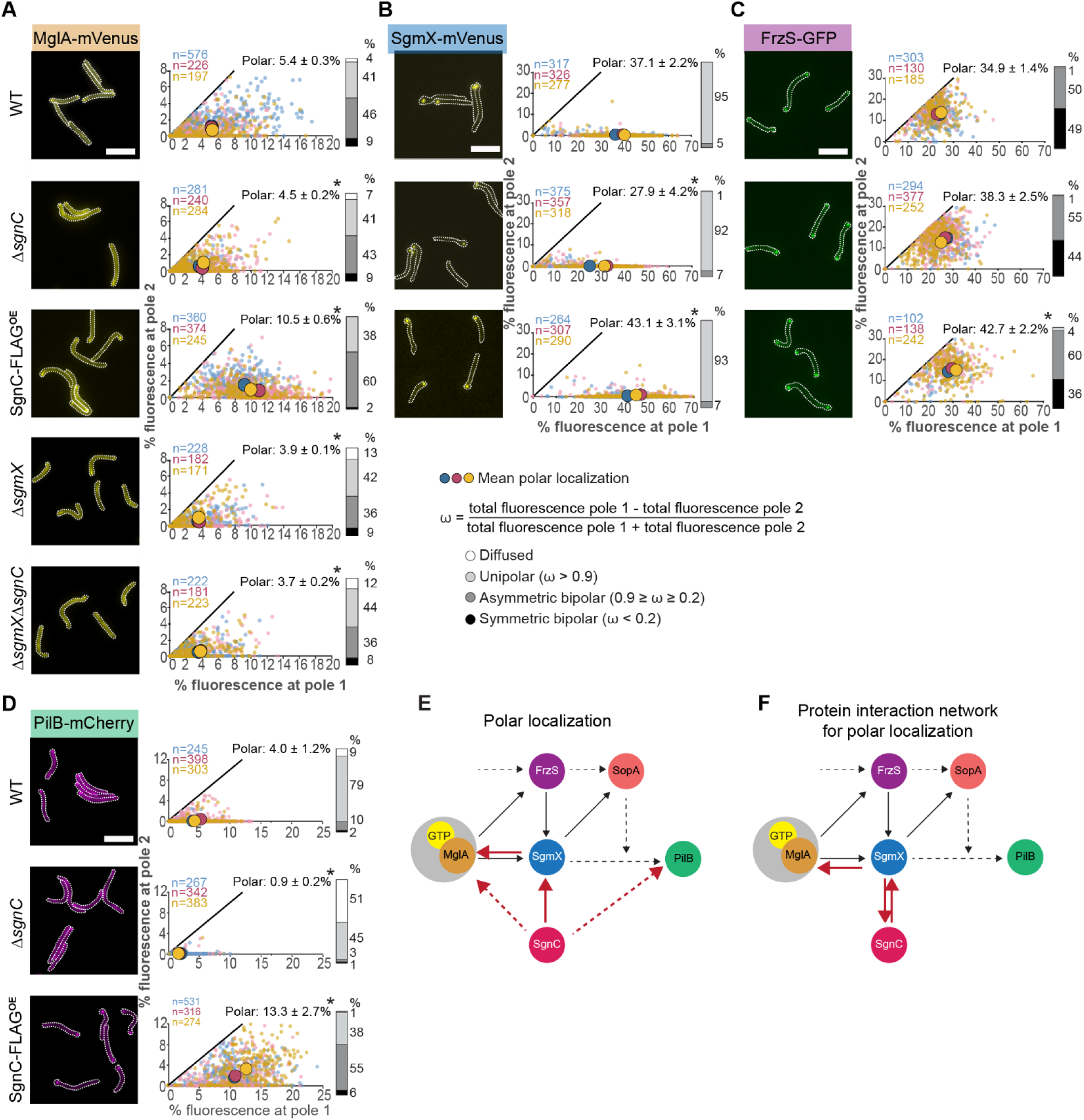
SgnC stimulates the polar localization of MglA, SgmX, and PilB at the leading cell pole. (A-D) Quantification of the polar localization of MglA-mVenus (A), SgmX-mVenus (B), FrzS-GFP (C), and PilB-mCherry (D). The fluorescence microscopy data were analyzed and presented as in Fig. 5B. Scale bars, 5µm. (E) Summary of effects of SgnC on the polar localization of MglA, SgmX, FrzS, and PilB. Black arrows, black dashed, and gray circle surrounding MglA-GTP as in Fig. 5D. Red arrows, increased polar recruitment of SgmX by direct interaction with SgnC and increased polar recruitment of MglA by direct interaction with SgmX. Dashed red arrows indicate indirect effects of SgnC *via* SgmX. Note that the effect of SgnC on FrzS polar localization is not included because it is only observed upon SgnC overexpression. (F) Summary of direct interactions for the polar localization of MglA, SgmX, PilB, SopA, PilB and SgnC. Black arrows, black dashed arrows, and gray circle surrounding MglA-GTP as in Fig. 5D. Red arrows, interactions leading to polar recruitment of SgnC and stimulation of SgmX and MglA polar localization by SgnC *via* direct interactions.

In SgnC-FLAG^OE^ cells, the polar localization pattern of MglA-mVenus was only slightly changed; however, the mean polar signal was significantly increased from 5.4% to 10.5% (∼95 increase) (Fig. 6A). Similarly, the polar localization pattern of SgmX-mVenus was only slightly changed in the SgnC-FLAG^OE^ cells; however, the mean polar signal was significantly increased from 37.1% to 43.1% (∼16% increase) (Fig. 6B). The polar localization pattern of FrzS-GFP was also only slightly changed in the SgnC-FLAG^OE^ cells; however, the mean polar signal was significantly increased from 34.9% to 42.6% (∼22% increase) (Fig. 6C). Finally, the mean polar signal of PilB-mCherry was significantly increased from 3.6% to 12.3% (∼240% increase) in SgnC-FLAG^OE^ cells and with more cells having a bipolar localization pattern (Fig. 6D).

Based on these findings we conclude that SgnC stimulates the polar localization of MglA, SgmX, and PilB at the leading pole (Fig. 6E). On the other hand, SgnC at native levels is not important for the polar localization of FrzS-GFP, while SgnC overexpression stimulates the polar localization of FrzS-GFP.

Because SgnC directly interacts with SgmX, we speculated that the stimulation of MglA-mVenus and PilB-mCherry polar localization by SgnC was through its interaction with SgmX (Fig. 6E). To test this idea, we investigated the polar localization of MglA-mVenus in Δ*sgmX* and Δ*sgmX*Δ*sgnC* cells. The absence of SgmX and/or SgnC did not affect the accumulation level of MglA (Fig. S7D). In the absence of SgmX, the polar localization pattern of MglA-mVenus was only slightly changed compared to WT; however, the mean polar signal was significantly decreased from 5.4% to 3.9% (∼28% reduction) (Fig. 6A). Importantly, the mean polar signal was not further reduced in the absence of both SgmX and SgnC (Fig. 6A). Thus, SgmX and SgnC do not have an additive effect on MglA-mVenus polar localization, supporting that the effect of SgnC on MglA-mVenus polar localization is indirect *via* SgmX (Fig. 6E). Similarly, we suggest that the effect of SgnC on the polar localization of PilB-mCherry is indirect through its direct interaction with SgmX (Fig. 6E). However, because SgmX is essential for PilB-mCherry localization (33), we could not test this hypothesis using a similar approach. Likewise, we suggest that the effect of SgnC overexpression on FrzS polar localization is indirect and caused by the increase in polarly localized MglA.

Collectively, based on the BACTH analyses (Fig. 4C), the localization dependencies described in Fig. 5B, D and Fig. 6A-E as well as previous findings, we suggest that SgmX recruits SgnC to the leading cell pole by direct interaction and that SgnC, in turn, stimulates SgmX polar localization at this pole establishing a positive feedback (Fig. 6F). The increase in polarly localized SgmX, in turn, by direct interaction results in increased polar localization of MglA establishing a second positive feedback (Fig. 6F) as well as increased polar localization of PilB by an unknown mechanism.

### SgnC inhibits the polar localization of FrzZ∼P at the leading pole

Next, we investigated the link between SgnC and the inhibition of Frz-dependent reversals. We first asked whether this effect on the reversal frequency depends on the polar localization of SgnC. To this end, we determined the reversal frequency of Δ*sgmX* cells in which SgnC polar localization is abolished but SgnC still accumulates (Fig. 5A, C). Because Δ*sgmX* cells cannot move by T4aP-dependent motility (33, 46), we determined the reversal frequency of single cells moving by gliding on 1.5% agar. We observed that the Δ*sgmX* mutant had a hyper-reversal phenotype similar to the Δ*sgnC* mutant (Fig. 7A). Moreover, and similar to the Δ*sgnC* mutant, the hyper-reversal phenotype of the Δ*sgmX* mutant was Frz-dependent (Fig. 7A). These findings suggest that the effect of SgnC on the reversal frequency depends on its localization at the leading pole.

**Fig 7:**
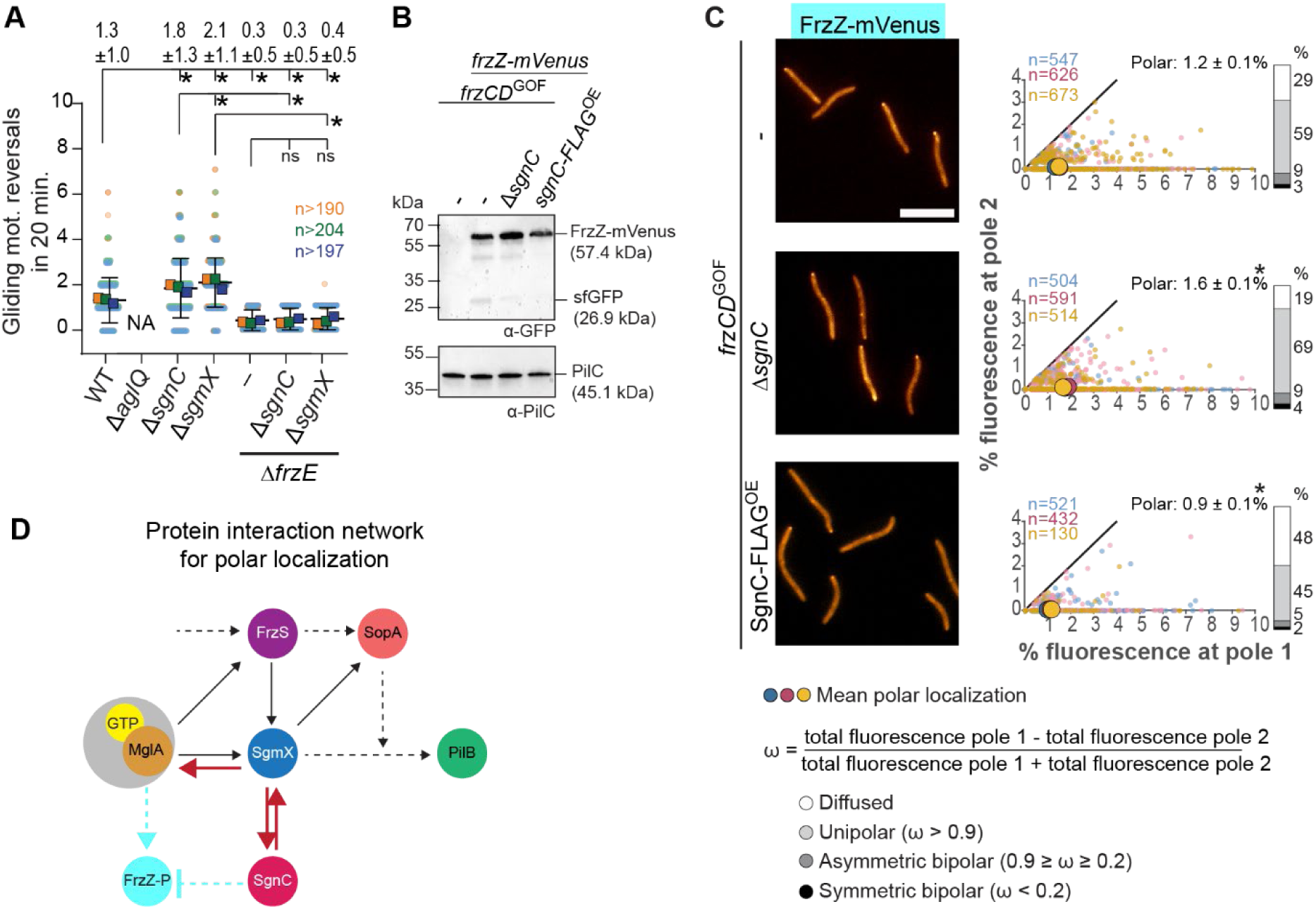
SgnC inhibits polar localization of FrzZ∼P at the leading cell pole. (A) SgmC inhibits reversals in a Frz-dependent manner. Gliding was measured for single cells on 1.5% agar supplemented with 0.5% CTT. Individual data points from *n*=3 biological replicates are presented and analyzed as in Fig. 3D. (B) Immunoblots to assess FrzZ-mVenus abundance. Protein from total cell extracts of 10^8^ cells from exponentially growing suspension cultures of the indicated strains was separated by SDS-PAGE and probed with α-GFP antibodies (top) and after stripping with α-PilC antibodies as a loading control (bottom). The *sgnC-FLAG*^OE^ strain contain the Δ*sgnC* mutation. (C) Quantification of the polar localization of FrzZ-mVenus. The fluorescence microscopy data are presented as in Fig. 5B. Scale bar, 5µm. (D) Summary of interactions for the polar recruitment of FrzZ∼P, SgnC, MglA, SgmX, FrzS, SopA, and PilB. Black arrows, black dashed arrows, gray circle, and red arrows as in Fig. 6F. Cyan dashed arrows, stimulation of FrzZ∼P polar localization by MglA and inhibition by SgnC by unknown mechanisms.

Therefore, we first considered that SgnC at native levels stimulates the recruitment of SgmX, MglA, and PilB to the leading pole (Fig. 6F). Among these three proteins, only altered localization of MglA has been shown to cause an altered reversal frequency. In particular, mutants that lack MglB/RomY GAP activity hyper-reverse (29, 31, 32, 35). However, in these mutants, MglA polar localization is increased and more bipolar symmetrical, and the hyper-reversals are Frz-independent (29, 31, 32, 35). Conversely, a mutant that lacks the adaptor protein MglC hypo-reverses (42). In this mutant, MglA polar localization is reduced and the mutant has reduced sensitivity to Frz signaling (36). The Δ*sgnC* mutant also has decreased polar localization of MglA but a Frz-dependent hyper-reversal phenotype, suggesting that it is not simply the reduced MglA polar localization that causes the Frz-dependent hyper-reversal phenotype. We next considered that FrzZ∼P and FrzX∼P, the two output response regulators of the Frz system, localize at the leading and lagging pole, respectively to implement the polarity switch (39, 40). The leading pole localization of FrzZ∼P depends on MglA (39). Because polar MglA-mVenus localization is reduced in the Δ*sgnC* mutant, we would have predicted that this mutant would less efficiently recruit FrzZ∼P to the leading pole and, therefore, hypo-reverse. Yet, we observe that the Δ*sgnC* mutant has a hyper-reversal phenotype, supporting that it is not simply the reduced MglA polar localization that causes the hyper-reversals.

Based on these considerations, we hypothesized that SgnC could interfere with the recruitment of FrzZ∼P to the leading pole. To this end, we determined the polar localization of a fully active FrzZ-mVenus fusion (39) expressed from the native locus in the absence of or upon overexpression of SgnC. Because FrzZ-mVenus only formed very faint clusters at the leading pole in WT (39), we analyzed its polar localization in the *frzCD*^GOF^ mutant, in which the level of polarly localized FrzZ∼P is highly increased (39). We observed that FrzZ-mVenus accumulated at the same level in the absence of SgnC and upon overexpression of SgnC-FLAG (Fig. 7B). We confirmed (39) that FrzZ-mVenus localized mostly unipolarly (59%) in otherwise WT (Fig. 7C). In the Δ*sgnC* mutant, the polar localization pattern was similar but the mean polar FrzZ-mVenus signal was significantly increased from 1.2% to 1.6% (∼33% increase) (Fig. 7C). Conversely, upon overexpression of SgnC-FLAG, the mean polar FrzZ-mVenus signal was significantly decreased to 0.9% (∼25% reduction) and the percentage of cells having a polar cluster decreased by 19% (Fig. 7C).

These observations are in agreement with SgnC inhibiting the polar localization of FrzZ∼P at the leading pole. Because (1) SgmX and MglA polar localization is reduced in the Δ*sgnC* mutant but FrzZ∼P localization increased, and (2) SgmX and MglA polar localization is increased upon SgnC overexpression but FrzZ∼P localization decreased, our data support that SgnC (and not SgmX or MglA) inhibits FrzZ∼P recruitment to the leading pole (Fig. 7D).

## Discussion

In *M*. *xanthus*, the activity of the small GTPase MglA of the polarity module is spatially restricted to the leading pole, thereby enabling persistent unidirectional translocation across surfaces. The Frz system, by acting on the polarity module, causes polarity inversions, thereby enabling cellular reversals. Here, we sought to identify additional regulators of T4aP-dependent motility in *M. xanthus*. Using a candidate approach, we identify the PatA-like response regulator SgnC as a novel regulator of not only T4aP-dependent motility but also gliding motility. We provide evidence that SgnC functions at the interface of leading/lagging polarity maintenance by the polarity module and polarity inversion by the Frz system. In doing so, SgnC helps maintain leading/lagging polarity and prevent inappropriate Frz-induced reversals.

SgnC localizes to the leading pole by direct interaction with SgmX, an MglA effector for stimulation of T4aP-dependent motility (Fig. 7D). At this pole, MglA, SgmX and SgnC establish two interconnected positive feedbacks in which MglA/SgmX mutually stimulate their polar localization and SgmX/SgnC mutually stimulate their polar localization (Fig. 7D). Thus, SgnC stimulates the polar localization of MglA. Based on these observations, we propose that one function of SgnC, by stimulating MglA polar localization, is to increase the robustness with which leading/lagging polarity is maintained. SgnC also inhibits the recruitment of FrzZ∼P to the leading pole, while MglA is essential for this recruitment (39) (Fig. 7D). Thus, in principle, SgnC and MglA have opposite effects on FrzZ∼P recruitment to the leading pole. However, because SgnC and MglA are connected *via* the MglA/SgmX/SgnC positive feedbacks, both proteins have a negative as well as a positive effect on FrzZ∼P recruitment (Fig. 7D). The absence of SgnC caused reduced polar localization of MglA but increased polar localization of FrzZ∼P, while SgnC overexpression caused increased polar localization of MglA but decreased polar localization of FrzZ∼P. These observations argue that the negative effect of SgnC on FrzZ∼P polar localization dominates over the positive effect of MglA on FrzZ∼P polar localization. According to this logic (1) cells lacking SgnC hyper-reverse because FrzZ∼P is more efficiently recruited to the leading pole, and (2) cells overexpressing SgnC hypo-reverse because FrzZ∼P is less efficiently recruited to the leading pole. Nevertheless, WT with native levels of SgnC reverses in response to Frz signaling. Based on these observations, we propose that a second function of SgnC at the leading pole is to specifically inhibit the binding of FrzZ∼P at low Frz signaling levels. We also propose that at Frz signaling levels sufficient to induce a reversal, SgnC at the leading pole is not sufficient to outcompete FrzZ∼P (Fig. 7D) and, therefore, the polarity switch is implemented. In this model, SgnC serves to reduce the sensitivity of the polarity module to FrzZ∼P. It has been suggested that FrzZ∼P stimulates the unbinding of MglA at the leading pole (40). Because SgnC stimulates polar localization of MglA *via* the MglA/SgmX/SgnC positive feedbacks, we suggest that the reduced level of polar MglA in the absence of SgnC contributes to the increased sensitivity of the polarity module to Frz signaling (resulting in hyper-reversals). Conversely, the increased level of polarly localized MglA upon SgnC overexpression could contribute to a decreased sensitivity of the polarity module to Frz signaling (resulting in hypo-reversals). In total, we propose that SgnC at the leading pole acts at the interface between the polarity module and the Frz system and serve to help maintain leading/lagging polarity and reduce the sensitivity of the polarity module to Frz signaling, and specifically FrzZ∼P, *via* two mechanisms (1) stimulating MglA polar localization, and (2) inhibiting FrzZ∼P polar localization. The functional outcomes of these two mechanisms would make the polarity module more robust against low Frz signaling levels between reversals. The persistent unidirectional movement of *M. xanthus* cells requires the maintenance of leading/lagging polarity. The results reported here suggest that SgnC is a key component supporting the maintenance of this polarity.

FrzE is a hybrid kinase in which the C-terminal receiver domain (FrzE^Rec^) has been suggested to act as a phosphate sink and to inhibit FrzE kinase activity at low, noisy signaling levels (66, 84, 85), thereby inhibiting FrzZ and FrzX phosphorylation and cellular reversals at low, noisy signaling levels. Altogether, we, therefore, suggest that two mechanisms, one FrzE^Rec^-dependent and one SgnC-dependent, function to decrease the sensitivity of the polarity module to low, noisy Frz signaling levels. In this way, low, noisy signaling levels by the Frz system would not lead to reversals. Upon a high level of Frz signaling both mechanisms would be overcome, the polarity inversion switch implemented, and a cellular reversal follows. It is not known how MglA is involved in recruiting FrzZ∼P to the leading pole or how SgnC inhibits FrzZ∼P recruitment to the leading pole. In the future, it will be important to address these two mechanism to obtain a more complete understanding of how the Frz system interfaces with the polarity module.

The two motility systems of *M. xanthus* are jointly regulated by the polarity module and the Frz system. Consistently, SgnC inhibits Frz-dependent cellular reversals in both motility systems without causing direct motility defects. Still, the interactions of SgnC reported here relate to the T4aP-dependent motility system. In particular, the MglA/SgmX interaction is essential for T4aP formation and T4aP-dependent motility. Therefore, we conclude that the altered localization of MglA, SgmX, FrzS and PilB upon lack or overexpression of SgnC are not sufficient to cause *bona fide* T4aP-dependent motility defects; similarly, the altered localization of MglA is not sufficient to cause defects in gliding motility.

SgnC resembles the PatA-like response regulators that regulate T4aP-dependent motility in *Synechocystis*. However, unlike the *Synechocystis* proteins, the α-clip insertion in the SgnC PATAN domain is a MshEN_N domain and this domain binds c-di-GMP with a low affinity. *M. xanthus* encodes 11 proteins predicted to have diguanylate cyclase (DGC) activity, and among these, only DmxA functions in motility (55). DmxA localizes to the cell division septum and its DGC activity is switched on late during cytokinesis, resulting in a dramatic but transient increase in the c-di-GMP concentration (86). This burst in c-di-GMP ensures the equal incorporation of structural motility proteins and proteins of the polarity module at the new cell poles of the two daughters. Importantly, the c-di-GMP concentration in unsynchronized populations of WT and Δ*dmxA* cells is similar (1.4±0.5 µM) (86, 87) and several-fold lower than the K_D_ of SgnC for c-di-GMP (> 40 µM). Consistently, SgnC function is independent of c-di-GMP binding under the conditions tested. Interestingly, the PilZ domain-containing protein PixA, which by an unknown mechanism regulates the reversal frequency in a Frz-independent manner, also binds c-di-GMP and PixA function is also independent of c-di-GMP binding (88).

Among the 15 PATAN domain-containing proteins identified in *M. xanthus*, SgmC and PglH have previously been implicated in motility and/or its regulation (53, 54). Among the six PATAN domain-containing proteins with a MshEN_N domain in the α-clip insertion, our genetic analyses also implicated MXAN3211, MXAN4739 and MXAN5196 in motility. In the future, it will be interesting to investigate the mechanism of these potential regulators of motility in *M. xanthus*.

## Supporting information

All Supplementary Information

## Acknowledgment

We thank Dr. Anke Treuner-Lange for many helpful discussions and supervision as well as Anna Louise Herring, Dr. Luis Carreira, Dr. Daniela Keilberg, and Dr. Franziska Müller for plasmids and strains. This work was supported by the Max Planck Society.

## Availability of data and materials

The authors declare that all data supporting this study are available within the article and its Supplementary Information files. All materials used in the study are available from the corresponding author.

## Materials & Methods

### Growth of *M. xanthus* and *E. coli* strains

All *M. xanthus* and *Escherichia coli* strains used in this study and are listed in Table S2. All *M. xanthus* strains are derivatives of the DK1622 WT strain (89) *M. xanthus* cells were grown at 32°C in 1% Casitone Tris (CTT) broth (1% [w/v] Bacto Casitone (Gibco), 10 mM Tris-HCl pH 8.0, 1 mM K_2_HPO_4_-KH_2_PO_4_ pH 7.6, 8 mM MgSO_4_) or on 1.5% agar supplemented with 1% CTT broth and kanamycin (50 µg mL^−1^) or oxytetracycline (10 µg mL^−1^). Growth in suspension culture was followed by measuring the optical density at 550nm (OD_550_). In-frame deletion mutants of *M. xanthus* were generated by two-step homologous recombination as described (90). All DNA fragments generated by PCR were verified by sequencing. Plasmids were integrated in a single copy by site-specific recombination at the Mx8 *attB* site or by homologous recombination at the *18-19* intergenic locus for expression from P_van_ (91). All plasmids were verified by DNA sequencing, and all strains were verified by PCR. Plasmids and primers used in this work are listed in Tables S3 and S4, respectively. Plasmids were propagated in *E. coli* NEB Turbo cells (New England Biolabs). *E. coli* cells were grown at 37°C in lysogeny broth (LB) (92) or on plates containing LB supplemented with 1.5% agar with antibiotics added when required.

### Colony-based motility assays

Colony-based motility assays for *M. xanthus* were done as described with minor modifications (59). Briefly, exponentially growing *M. xanthus* cultures were harvested at 8,000 *g*, 10 min at room temperature (RT), and resuspended in 1% CTT to a calculated density of 7×10^9^ cells mL^-1^. 5 µL aliquots of cell suspensions were spotted on 0.5% or 1.5% agar plates supplemented with 0.5% CTT and incubated at 32°C. Cells were imaged at 24 h using a M205FA Stereomicroscope (Leica) and a DMi8 inverted microscope (Leica) equipped with a Hamamatsu ORCA-Flash4.0 V2 digital CMOS C11440 camera (Hamamatsu Photonics) and DFC9000 GT camera (Leica), respectively.

### Single-cell-based motility assays

Single cell-based motility assays were done as described with minor modifications (34). Briefly, to visualize single cells moving by T4aP-dependent motility, 5 µL exponentially growing cells in suspension were placed in a 24-well polystyrene plate (Falcon). After 10 min incubation in the dark at RT, 200 µL of 1% methylcellulose in MMC buffer (10 mM 3-(N-morpholino)propanesulfonic acid (MOPS), 4 mM MgSO_4_, 2 mM CaCl_2_, pH 7.6) were added, and cells incubated for 30 min in the dark at RT. Cells were imaged for 15 min with 20 s intervals. To visualize individual cells moving by gliding, exponentially growing cells in suspension were harvested and then resuspended to a calculated density of 2×10^9^ mL^-1^ and 2 µL spotted on a glass coverslip and then covered with an agarose pad of 1.5% SeaKem LE agarose (Cambrex) supplemented with 0.5% CTT. Cells were incubated 30 min h at 32°C and then visualized for 20 min with 30 s intervals at RT. Cells were analyzed using a DMi8 Inverted microscope and imaged using a DFC9000 GT camera. Cells were tracked using ImageJ v1.54k (93). In both assays, only cells that moved for the entire recording period were included.

### Immunoblot analysis

Immunoblots were performed as described (94). Rabbit polyclonal α-PilC (50) (1:5,000 dilution), α-mCherry (dilution: 1:1000) (BioVision), and α-FLAG (Rockland, 1:1,500 dilution) antibodies were used together with horseradish peroxidase (HRP)-conjugated goat anti-rabbit immunoglobulin G (Sigma-Aldrich) as a secondary antibody (1:15,000 dilution). Monoclonal mouse antibodies were used to detect GFP-tagged proteins (Roche; dilution 1:2,000) together with horseradish peroxidase-conjugated sheep anti-mouse immunoglobulin G (GE Healthcare) as a secondary antibody (dilution 1:2,000). Blots were developed with Luminata Western HRP Substrate (Millipore) on a LAS-4000 imager (Fujifilm) or an Amersham ImageQuant800 imager (Cytiva).

### Protein Purification

For purification of His_6_-MalE-tagged SgnC variants, proteins were expressed in *E. coli* Rosetta 2 (DE3) (Novagen) at 37°C in LB supplemented with 0.5% glucose, 100 µg mL^-1^ carbenicillin, and 30 µg mL^-1^ chloramphenicol. At OD_600_=0.5, protein expression was induced by the addition of Isopropyl β-d-1-thiogalactopyranoside (IPTG) to a final concentration of 500 µM, and the culture shifted to 18°C and incubated overnight. Cells were harvested and washed in Wash buffer (50 mM Tris-HCl pH 7.5, 150 mM NaCl, 1 mM EDTA, 5% (v/v) glycerol), resuspended in 50 mL lysis buffer (50 mL of Wash buffer supplemented with 100 µg mL^-1^ phenylmethylsulfonyl fluoride (PMSF), 10 U mL^-1^ DNase 1 (Thermo Scientific), and one cOmplete Protease Inhibitor Cocktail Tablette (Roche)), and lysed by sonication for ten cycles of 30 pulses of sonication and 30 s breaks using a Hielscher UP200st set to pulse = 70%, amplitude = 70%. The lysate was cleared by centrifugation (16,000 *g*, 4°C, 30 min) and loaded onto a 5 mL MBPTrapHP column (GE Healthcare) equilibrated with Wash buffer. The column was washed with 20 volumes of Wash buffer and protein eluted with elution buffer (50mM Tris-HCl pH 7.5, 150NaCl, 1mM EDTA, 1mM DTT, 5% glycerol, 10mM maltose). Fractions containing His_6_-MalE-SgnC variants were pooled and loaded onto a HiLoad 16/600 Superdex 200pg (GE Healthcare) size exclusion chromatography column, which was equilibrated with Gefi buffer (50 mM Tris-HCl pH 7.5, 150 mM NaCl, 5 mM MgCl_2_, 1 mM DTT, 5% (v/v) glycerol), and protein eluted using Gefi buffer. Purified protein was either used immediately or snap-frozen and stored at - 80°C in Gefi buffer. Protein concentrations were determined using the Pierce 660nm Protein Assay Reagent (Thermo Scientific). To calibrate the HiLoad 16/600 Superdex 200pg column, Gel Filtration Calibration Kit Low Molecular Weight and Gel Filtration Calibration Kit High Molecular Weight (Cytiva) were used.

### *In vitro* c-di-GMP binding assay

Bio-layer interferometry was performed using the BLItz system (ForteBio) and a Streptavidin SA biosensor (ForteBio) as described (86). Briefly, 500 nM biotinylated c-di-GMP (Biolog) in Gefi buffer supplemented with 0.02% (v/v) Tween-20 was immobilized onto the biosensors for 120 s, and unbound molecules washed off for 30 s. Association and dissociation of a protein were carried out for 120 and 120 s respectively. Binding was fitted to the “One site – Total” binding model in GraphPad Prism.

### BACTH assays

BACTH assays were performed according to the manufacturer’s protocol (Euromedex). Briefly, plasmids encoding full-length SgnC, MglA, FrzS, SgmX, SopA, or PilB fused N-terminally or C-terminally to the T25 or C-terminally to T18 *B. pertussis* adenylate cyclase (CyaA) fragments were transformed into *E. coli* BTH101 cells in pairs. As a positive control, BTH101 cells co-transformed with the plasmids pKT25-Zip and pUT18C-Zip, which encode leucine zipper fused to T18 and T25 fragments, were used. Additionally, each plasmid used in the screen was co-transformed with an empty pKT25, pKNT25 or pUC18C plasmid as a negative control. Colonies from co-transformations were inoculated into 200 µL LB broth containing streptomycin (40 µg mL^-1^), carbenicillin (100 µg mL^-1^), and kanamycin (50 µg mL^-1^) and incubated at 37°C for 3 h. From each culture, 5 µL were spotted onto LB agar plates containing streptomycin (40 µg mL^-1^), carbenicillin (100 µg mL^-1^), and kanamycin (50 µg mL^-1^), IPTG (0.5 mM), and 5-bromo-4-chloro-3-indolyl-β-D-galactopyranoside (X-gal) (40 µg mL^-1^). After incubation at 30°C for 24-36 h in the dark, colonies were imaged. Each experiment was performed in two biological replicates and with two technical replicates.

### Fluorescence microscopy and image analysis

For fluorescence microscopy, exponentially growing cells were visualized as described (95). Briefly, 5 µL of cells in suspension culture were placed on a glass coverslide. Cells were then covered with a thin pad of 1% SeaKem LE agarose (Cambrex) supplemented with 0.2% CTT broth. After incubation in the dark for 30 min at 32°C, cells were visualized using a temperature-controlled DMi8 inverted microscope, and phase contrast and fluorescence images were acquired using a Hamamatsu ORCA-flash V2 Digital CMOS camera using the LASX software (Leica Microsystems). Microscope images were processed with Metamorph software (Molecular Devices) and cell masks determined from the phase contrast images using Oufti (96), and manually corrected when necessary. The fluorescence from the determined cell masks was quantified in MATLAB (Mathworks) using custom scripts (38). Briefly, cells were segmented, and polar clusters were identified as having an average fluorescence signal of 1.3 STDEV (FrzZ), 1.5 STDEV (MglA) or 2.0 STDEV (all other proteins), above the mean cytoplasmic fluorescence, and a size of three or more pixels. For each cell with polar clusters, an asymmetry index (ω) was calculated from the equation: ω=((total fluorescence at pole 1-total fluorescence at pole 2))/((total fluorescence at pole 1+total fluorescence at pole 2)). By definition, pole 1 was assigned to the pole with the highest fluorescence. While ω > 0.9 defines unipolar localization, 0.9 ≥ ω ≥ 0.2 defines asymmetric bipolar localization, and ω < 0.2 defines symmetric bipolar localization. When no polar signal was detected, the localization was determined as diffused.

### Whole-cell proteomics

To perform whole-cell proteomics experiments, a protocol based on (71) was used. Briefly, *M. xanthus* cells were grown on 1.5% agar plates supplemented with 1% CTT broth and appropriate antibiotics for 72 h at 32°C. From these plates, 35 mg cells per replicate were washed with 500 μL 1× phosphate-buffered saline (PBS) (137 mM NaCl, 2.7 mM KCl, 10 mM Na_2_HPO_4_, 1.8 mM KH_2_PO_4_, pH 7.5) supplemented with cOmplete EDTA-free Protease Inhibitor Cocktail Tablette (Roche) twice. Cells were lysed in 200 μL 2% (w/v) sodium lauroyl sarcosinate (SLS) with incubation at 95°C for 1h. After the cell debris was cleared, the supernatant was mixed with 1.2 mL freezer-cold acetone and incubated at - 20°C overnight. Proteins were precipitated by centrifugation at 10,000 *g* for 15 min at 4°C. The protein pellets were washed with 750 μL freezer-cold methanol, dried, and the methanol completely removed. The precipitated protein pellet was solubilized using 200 μL 0.5% SLS and heat exposure. The protein amount was determined by bicinchoninic acid (BCA) assay (Thermo Fisher Scientific). Next, proteins were reduced using 5 mM Tris (2-carboxyethyl) phosphine (Thermo Fisher Scientific) at 90°C for 15 min and alkylated with 10 mM iodoacetamid (Sigma Aldrich) at 25°C for 30 min in the dark. 50 µg protein was digested using 1 µg trypsin (Serva) at 30°C overnight.

Following digestion, SLS was precipitated through acidification. Next, the peptides were desalted by using C18 solid phase extraction cartridges (Macherey-Nagel), which were prepared for loading the peptide sample by first adding acetonitrile (ACN), followed by 0.1% trifluoroacetic acid (TFA, Thermo Fisher Scientific). The cartridges were equilibrated, peptides were loaded, and washed with buffer containing 5% ACN/0.1% TFA. Peptides were eluted with 50% CAN/0.1% TFA. Dried peptides were reconstituted in 0.1% TFA and then analyzed using liquid-chromatography-mass spectrometry (LC-MS) on an Ultimate 3000 RSLC nano connected to an Exploris 480 Mass Spectrometer (all Thermo Fisher Scientific) and a HPLC C18 column packed in-house (75 μm×42 cm). Peptides were separated using the following gradient: 94% solvent A (0.15% formic acid) and 6% solvent B (99.85% ACN, 0.15% formic acid) to 25% solvent B over 95 min at a flow rate of 300 nL min^−1^, followed by an additional increase of solvent B to 35% over 25 min.

MS raw data was acquired in data-independent acquisition (DIA) mode. Briefly, the spray voltage was set to 2.3 kV, the funnel radio frequency level was set to 40, and the ion transfer capillary was heated to 275 °C. For DIA experiments, full MS resolutions were set to 120,000 at m/z 200 and full MS, with the AGC (automatic gain control) target set to 300 % and ion accumulation time (IT) of 50 ms. The AGC target value for fragment spectra was set to 3000%. 45 windows, each set to 14 Da plus 1 Da overlap, were used. The resolution was set to 15,000 with MS/MS IT to 22 ms. Stepped HCD high energy collision dissociation (HCD) collision energies of 25, 27.5, 30% were applied. MS1 data was acquired in profile mode, and MS2 DIA data in centroid mode.

DIA data analysis was performed using the neural network (NN)-based DIA-NN suite version 1.8 (97) in combination with a *M. xanthus* protein database from UniProt. A dataset centric spectral library was generated for the DIA analysis. DIA-NN applied noise interference correction (mass correction, RT prediction and precursor/fragment co-elution correlation) and peptide precursor signal extraction from the raw DIA-NN data. The following settings were used for the analysis: Full tryptic digestion with two missed cleavage sites was allowed, with oxidized methionines and carbamidomethylated cysteines as modifications. “Match between runs” and “remove likely interferences” were enabled. The NN classifier was set to the single-pass mode, and protein inference was based on genes. Quantification was performed using the “any LC (high accuracy)” strategy, with cross-run normalization set to RT-dependent. Library generation was set to smart profiling. Outputs from DIA-NN were further evaluated using a SafeQuant (98, 99) script modified to process DIA-NN results. For each strain, *n*=4 biological replicates were analyzed. The mass spectrometry proteomics data of whole cell proteomics experiments have been deposited to the ProteomeXchange Consortium (100) *via* the PRIDE (101) partner repository with the dataset identifier PXD062429.

### Proximity labeling

Proximity-dependent biotinylation assays were performed as described (63). Briefly, *M. xanthus* strains expressing the bait or the control protein were diluted in 40 mL 1% CTT broth to OD_550_ = 0.05. These cell suspensions were transferred to Petri dishes (Ø = 150 mm, three Petri dishes for each replicate). After incubation at 32°C in the dark for 8h without shaking, vanillate was added to induce the expression of the control protein, and the incubation was continued overnight. Then, for the labeling reaction, 50 μM biotin was added to each plate and the plates were incubated for 4h at 32°C in the dark without shaking. After labeling, cells from three plates for each replicate were harvested at 8,000 *g* for 5 min at RT. Cells were washed in 10 mL TPM (10 mM Tris-HCl, 1 mM potassium phosphate, 8 mM MgSO_4_, pH 7.6) thrice. Next, the cell pellets were lysed in 600 μL RIPA lysis buffer (50 mM Tris-HCl pH 7.0, 150 mM NaCl, 1% (v/v) Triton X-100, 0.5% (w/v) sodium deoxycholate (SDC), 0.2% (w/v) SDS) supplemented with one cOmplete Protease Inhibitor Cocktail Tablette (Roche) and 5 μL benzonase (Merck). The cell suspensions were sonicated for 30 s and the cell debris pelleted by centrifugation at 8,000 *g* for 10 min at 4°C. Then, 500 μL of the cleared lysate was added to an equilibrated G-25 desalting column. The protein concentration of the desalted lysate was measured using BCA assay (Thermo Fisher Scientific) supplemented with Ionic Detergent Compatibility Reagent (Thermo Scientific), and the protein concentration adjusted to 2 mg mL^-1^ in all samples. Next, 500 μL desalted lysate was mixed with 50 μL magnetic Pierce Streptavidin beads (Thermo Fisher Scientific) equilibrated in 500 μL RIPA buffer, and the mixture incubated for 1 h on a rotary shaker at 4°C with mild shaking. Next, the beads were harvested and washed twice in RIPA, twice in 1 M KCl, and thrice in 50 mM Tris-HCl pH 7.6. Proteins were digested by an on-bead digest using 1 µg trypsin overnight at 30°C in the presence of 1 mM TCEP. Following digestion, the peptides were further alkylated with 2 mM iodoacetamide and peptides purified using solid-phase extraction on Chromabond spin columns (Macherey-Nagel). Peptides were loaded on the LC-MS system described above. Peptide separation was carried out using a constant flow rate of 300 nL min^−1^ and a 45 min gradient from 6%‒35% LC buffer B (99.85% ACN/0.15% formic acid). Eluted peptides were ionized at 2.3 kV. MS raw data was acquired in data-dependent mode (DDA) with a MS1 resolution of 60,000 full width at half maximum (at m/z 200) followed by MS/MS scans of the most intense ions within 1 s (cycle 1 s). The dynamic exclusion time was set to 14 s, and the ion accumulation time was set to 50 ms for MS1 and 50 ms at 17,500 resolution for MS/MS scans. The AGC was set to 3×10^6^ for MS survey scans and 2×10^5^ for MS/MS scans. The quadrupole isolation was 1.5 m/z, collision was induced with an HCD collision energy of 27%.

MS raw data was analyzed with MaxQuant (102), and an *M. xanthus* UniProt database. MaxQuant was executed using standard settings without the “match between runs” option. The MaxQuant “proteinGroups.txt” output file was further processed by the SafeQuant R package for statistical analysis (98, 99). For each strain, *n*=4 biological replicates were analyzed. Proximity labeling experiment data have been deposited to the ProteomeXchange Consortium (100) *via* the PRIDE (101) partner repository with the dataset identifier PXD062346.

### Bioinformatics

Gene and protein sequences were fetched from the UniProt (103) database. Protein domains were identified using InterPro (IPR025497) and pFAM (PF14332) (104, 105) except for the MshEN_N domains, which were predicted by (56). Alignment of protein sequences was done using Clustal Omega Multiple Sequence Alignment tools (106) and visualized using BioEdit software (v7.0.5). Structure predictions using full-length protein sequences were done with AlphaFold (v. 2.3.5) using ColabFold (v. 1.5.2) (107, 108) and the Alphafold2_mmseqs2 notebook with default settings. To evaluate AlphaFold-generated models, predicted local distance difference test (pLDDT) and predicted alignment error (pAE) graphs of the five models generated by the Alphafold2_mmseqs2 notebook were made using a custom-made Matlab R2020a (The MathWorks) script. These models were ranked based on combined pLDDT and pAE values, with the best-ranked models used for further analysis and presentation. PyMOL version 2.4.1 (http://www.pymol.org/pymol) was used to analyze and visualize the models. Structural superimpositions were performed using the PyMOL Alignment plugin with default settings. The coordinates of all structural models generated in this study have been deposited in the Edmond research data repository under ref. (109).

### Statistics

Statistical analyses and the visualization of the data were performed using GraphPad Prism 10 (Dotmatics (San Diego, USA)).

### Plasmid construction

pOZ2 (for in-frame deletion construct of *MXAN4438*): The first and the last 15 bp were fused to obtain an in-frame deletion of *MXAN4438*. An upstream fragment (containing 972 bp upstream and the first 15 bp of *MXAN4438*) and a downstream fragment (containing 1008 bp downstream of the last 15 bp of *mxan4438*) were amplified from *M. xanthus* genomic DNA using primer pairs of MXAN4438_A & MXAN4438_B and MXAN4438_C & MXAN4438_D, respectively. These two fragments were then fused to each other with another PCR using the primers MXAN4438_A & MXAN4438_D. The fusion fragment was digested using HindIII and EcoRI enzymes and cloned into pBJ114.

pOZ7 (for in-frame deletion construct of *sgnC*): The first and the last 15 bp were fused to each other to get an in-frame deletion of *sgnC.* An upstream fragment (containing 1069 bp upstream and the first 15 bp of *sgnC*) and a downstream fragment containing 1000 bp downstream and the last 15 bp of *sgnC*) were amplified from *M. xanthus* genomic DNA using primer pairs of MXAN6627_A & MXAN6627_B and MXAN6627_C & MXAN6627_D, respectively. These two fragments were then fused to each other with another PCR using the primers MXAN6627_A & MXAN6627_D. The fusion fragment was digested using HindIII and EcoRI enzymes and cloned into pBJ114.

pOZ24 (for in-frame deletion construct of *MXAN3211*): The first and the last 15 bp were fused to each other to get an in-frame deletion of *MXAN3211*. An upstream fragment (containing 803 bp upstream and the first 15 bp of *MXAN3211*) and a downstream fragment (containing 937 bp downstream and the last 15 bp of *MXAN3211*) were amplified from *M. xanthus* genomic DNA using primer pairs of MXAN3211_A & MXAN3211_B and MXAN3211_C & MXAN3211_D, respectively. These two fragments were then fused to each other with another PCR using the primers MXAN3211_A & MXAN3211_D. The fusion fragment was digested using HindIII and EcoRI enzymes and cloned into pBJ114.

pOZ26 (for in-frame deletion construct of *MXAN1145*): The first and the last 15 bp were fused to each other to get an in-frame deletion of *MXAN1145*. An upstream fragment (containing 760 bp upstream and the first 15 bp of *MXAN1145*) and a downstream fragment (containing 723 bp downstream and the last 15 bp of *MXAN1145*) were amplified from *M. xanthus* genomic DNA using primer pairs of MXAN1145_A & MXAN1145_B and MXAN1145_C & MXAN1145_D, respectively. These two fragments were then fused to each other with another PCR using the primers MXAN1145_A & MXAN1145_D. The fusion fragment was digested using HindIII and EcoRI enzymes and cloned into pBJ114.

pSD002 (for generation of an in-frame deletion of *MXAN5196*): For the *MXAN5196* in-frame deletion, the first 108 bp and the last 111 bp of *MXAN5196* were fused to each other. Up- and downstream fragments were amplified from *M. xanthus* genomic DNA and then fused to each other via PCR using the fragments as template and the primers HindIII_5196_A & 5196_D_EcoRI. The final fragment was digested using HindIII and EcoRI and cloned into pBJ114.

pSD101 (for generation of in-frame deletion of *MXAN4739*): For the *MXAN4739* in-frame deletion, the first 15 bp and the last 15 bp of *MXAN4739* were fused to each other. Up- and downstream fragments were amplified from *M. xanthus* genomic DNA and then fused to each other via PCR using the fragments as template and the primers HindIII_4739_A & 4739_D_EcoRI. The final fragment was digested using HindIII and EcoRI and cloned into pBJ114.

pOZ10 (for *sgnC* replacement by *sgnC-FLAG* at native site): An upstream fragment (containing 1069 bp upstream and of *sgnC, sgnC* without a stop codon and a FLAG-tag) and a downstream fragment containing 1000 bp downstream of *sgnC* as well as the FLAG-tag) were amplified from *M. xanthus* gDNA using primer pairs of MXAN6627_A & MXAN6627-FLAG_B and MXAN6627-FLAG_C & MXAN6627_D, respectively. These two fragments were then fused to each other with another PCR using the primers MXAN6627_A & MXAN6627_D. The fusion fragment was digested using HindIII and EcoRI enzymes and cloned into pBJ114.

pOZ11 (for integration of P*_pilA_ sgnC-FLAG* at the Mx8 *attB* site): The *sgnC-FLAG* fragment was amplified from pOZ10 plasmid using primers MXAN6627-FLAG-XbaI & MXAN6627-FLAG-HindIII. The PCR product was digested using XbaI and HindIII enzymes and cloned into pSW105.

pOZ14 (for *sgnC* replacement by *sgnC-sfGFP* at the native site): An upstream fragment (containing 300 bp upstream and of *sgnC, sgnC* without a stop codon, a linker, and a sfGFP tag) was amplified from pAHL10 plasmid using primers SgnC-sfGFP_A & SgnC-sfGFP_B. The downstream fragment containing 1000 bp downstream of *sgnC* as well as 16 bp of sfGFP tag) were amplified from *M. xanthus* genomic DNA using the primer pairs of SgnC-sfGFP_C & SgnC-sfGFP_D. These two fragments were then fused to each other with another PCR using the primers SgnC-sfGFP_A & SgnC-sfGFP_D. The fusion fragment was digested using XbaII and EcoRI enzymes and cloned into pBJ114.

pOZ20 (for expression of His_6_-MalE-SgnC in *E. coli*): Full-length *sgnC* fragment was amplified from *M. xanthus* genomic DNA using primers SgnC-BamHI and SgnC-EcoRI. This fragment was digested using BamHI and EcoRI enzymes and cloned into pMAL-c6t.

pALH10 (for integration of P*_sgnC_ sgnC-afGFP* at the Mx8 *attB* site): *sgnC* and 620 bp upstream of its start codon were amplified from *M. xanthus* genomic DNA with the primers 6627ALH6 and 6627ALH4. sfGFP was amplified with the primers DSZ48 and DSZ49. The two DNA fragments were fused by overlapping PCR. The resulting ALH6/DSZ49 fragment was digested with HindIII and XbaI and cloned into pSWU30.

pOZ32 (for integration of P*_pilA_ sgnC-sfGFP* at the Mx8 *attB* site): The *sgnC-sfGFP* fragment was amplified from pOZ14 using primers SgnC-XbaI and sfGFP-HindIII. The PCR product was digested using XbaI and HindIII enzymes and cloned into pSW105.

pOZ33 (for expression of His_6_-MalE-SgnC^G264I^ in *E. coli*): Full-legnth *sgnC*^G264I^ fragment was amplified from pOZ43 plasmid using primers SgnC-BamHI and SgnC-EcoRI. This fragment was digested using BamHI and EcoRI enzymes and cloned into pMAL-c6t.

pOZ40 (for *sgnC* replacement by *sgnC-mTurboFLAG* at the native site): To obtain the *sgnC-mTurboFLAG* encoding sequence, three fragments were amplified. The first fragment containing 464 bp upstream of *sgnC*, full-length *sgnC,* and a small linker was amplified from *M. xanthus* genomic DNA using primers SgnC-mTurbo_A & SgnC-mTurbo_B. The second sequence containing the linker and *mTurboFLAG* was amplified from pMH97 using primers SgnC-mTurbo_C & SgnC-mTurbo_D. The third fragment containing 12 bp of the mTurbo-FLAG and 600 bp of a downstream sequence of *sgnC* was amplified using primers SgnC-mTurbo_E & SgnC-mTurbo_F. Then, these fragments were fused with PCR using primer pairs of SgnC-mTurbo_A & SgnC-mTurbo_D, SgnC-mTurbo_C & SgnC-mTurbo_F and finally SgnC-mTurbo_A & SgnC-mTurbo_F to get the complete fragment. The final PCR product was digested with XbaI and EcoRI enzymes and clones into pBJ114.

pOZ41 (for integration of P*_pilA_ sgnC-mTurboFLAG* at the Mx8 *attB* site): The *sgnC-mTurboFLAG* fragment was amplified from pOZ40 using primers MXAN6627-FLAG-XbaI & MXAN6627-FLAG-HindIII_new. The PCR product was digested using XbaI and HindIII enzymes and cloned into pSW105.

pOZ43 (for integration of P*_sgnC_sgnC-sfGFP*^G264I^ at the Mx8 *attB* site): To obtain P*_sgnC_ sgnC-sfGFP*^G264I^, two DNA fragments were amplified. To get the first fragment with *sgnC*^G264I^, the 619 bp upstream of *sgnC* and the *sgnC* fragment with the point mutation was amplified from *M. xanthus* genomic DNA using primers ALH6 and SgnC_sng_A. The remaining fragment containing the point mutation, the linker, and *sfGFP* was amplified from pOZ14 using primers SgnC_sng_B & sfGFP-HindIII. These two fragments were then fused to each other with another PCR using the primers ALH6 & sfGFP-HindIII. The fusion fragment was digested using XbaI and HindIII enzymes and cloned into pSWU30.

pOZ57 (for *sgnC* in pKNT25 for BACTH assay): Full-length *sgnC* sequence was amplified from *M. xanthus* genomic DNA using primers SgnC_BACTH-XbaI & SgnC_BACTH-BamHI. The PCR product was digested using XbaI and BamHI enzymes and cloned into pKNT25.

pOZ58 (for *sgnC* in pKT25 for BACTH assay): Full-length *sgnC* sequence was amplified from *M. xanthus* gemic DNA using primers SgnC_BACTH-XbaI & SgnC_BACTH-BamHI. The PCR product was digested using XbaI and BamHI enzymes and cloned into pKT25.

pOZ60 (for *sgnC* in pUT18C for BACTH assay): Full-length *sgnC* sequence was amplified from *M. xanthus* genomic DNA using primers SgnC_BACTH-XbaI & SgnC_BACTH-BamHI. The PCR product was digested using XbaI and BamHI enzymes and cloned into pUT18C.

pLC60 (for *frzZ* replacement by *frzZ-mVenus* at native site): Three fragments containing, the last 500 bp of *frzZ, mVenus* and 500 bp downstream of *frzZ* were amplified and then fused together with overlay PCR reacting. The final fragment was fused with primers FrzZlast500_FW & FrzZ_D. The fusion fragment was digested using EcoRI and HindIII enzymes and cloned into pBJ114.

pLC68 (for *frzCD* replacement by *frzCD*^Δ6-153^ at native site): In order to obtain a deletion of residues 6-153 of *frzCD*, a fragment containing 485 bp upstream and the first 15 bp of *frzCD* and a fragment containing the last 795 bp of *frzCD* was amplified from *M. xanthus* genomic DNA. These two fragments were fused to each other via PCR using primers frzcd_cterm_A & frzcd_cterm_D. The final fragment was digested using EcoRI and HindIII and cloned into pBJ114.

