## Supplementary material for "SgnC, a PATAN domain-containing response regulator, links polarity maintenance to Frz-dependent reversal control to regulate motility in *Myxococcus xanthus*": All Supplementary Information

**This file contains:**

- Supplementary Figures 1-7
- Supplementary Tables 1-4
- Supplementary References

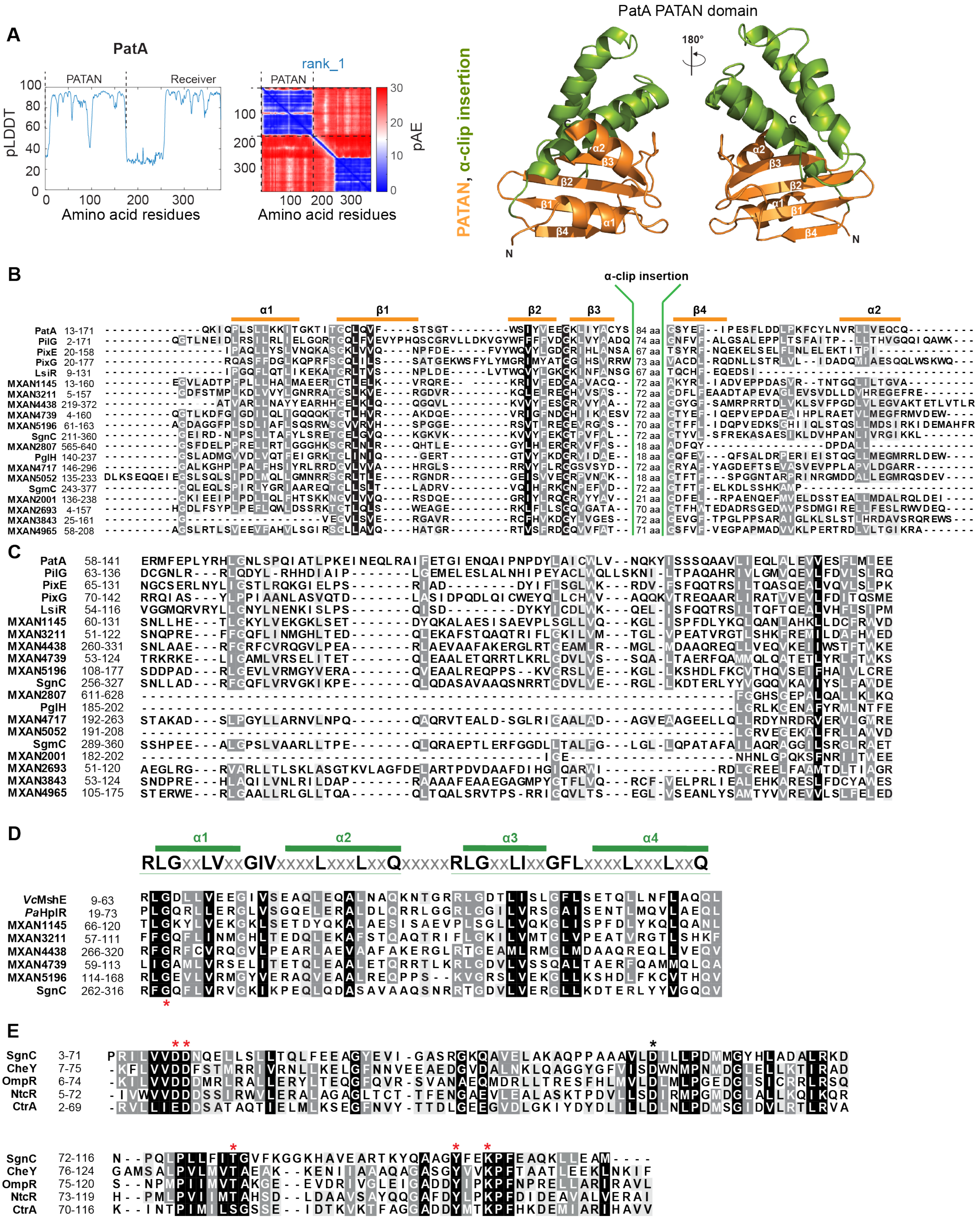

A
PatA
PATAN
Receiver
pLDDT
100
80
60
40
20
0
0 100 200 300
Amino acid residues
rank_1
PATAN
100
200
300
100 200 300
Amino acid residues
30
20
10
0
pAE
PATAN, α-clip insertion
PatA PATAN domain
180°
C
α2
β3
β2
β1
α1
β4
N
C
α2
β3
β2
α1
β1
β4
N
B
α-clip insertion
α1 β1 β2 β3 β4 α2
PatA 13-171 -------------QKIQPLSLLKKITGKTITGCLQVF----STSGT--------WSIYVEEGKLIYACYS 84 aa GSYEF--IPESFLDDLPKFCYLNVRLLVEQCQ---------
PilG 2-171 ---------QGTLNEIDLRSILRLIELGQRTGQLFVEVYPHQSCGRVLLDKVGYWFFFFVDGKLVYAADQ 74 aa GNFVF-ALGSALEPPLTSFAITP--LLTHVGQQIQAWK---
PixE 20-158 ----------------IPAQLLYSLVNQKASGKLVVQ----NPFDE-----FVYWQVYLGDGRIHLANSA 67 aa TSYRF-NQEKELSELFLNLELEKTITPI-------------
PixG 20-177 ----------------RQASFFDGLKQPRFSGQLILS----SATGEKWSFYLYMGRIMYATGGIHSVRRW 73 aa VACDL-RQDNLLSTRLVL--IDADQMIAESQQLWSKWQ---
LsiR 9-131 ----------------IPGQFLQTLIKEKATGRLTVS----NPLDE-----LVTWQVYLGKGKINFANSG 67 aa TQCHF-EQEDSI-----------------------------
MXAN1145 13-160 ---------EGVLADTPFPLLLHALMAEERTCTLELK----VRQRE-- -----KRIVFEDGAPVACQ-- 72 aa AKYRL-IADVEPPDASVR--TNTGQLILTGVA---------
MXAN3211 5-157 ----------GDFSTMPLKDLVVYLGNRRATGSLKVE----RGDVR--------KQLELREGHVVSAS-- 72 aa GDFLFEAADTAPEVAGLEVSVDLLDVHREGEFRE-------
MXAN4438 219-372 ---------------ATVARLLNAYYEARHHGELKLQ----QGQVL--------KVVYFESGRVVYAA-- 72 aa GGYGF-SAMRPRRTDLVKLSVFPGDLVLEGVAKTETLVTLR
MXAN4739 4-160 ---------QGTLKDFGIGDILQLIGQQQKTGTLHVR----AKDQE--------VRIGFNDGHIIKAESV 72 aa GTYEF-IQEPVEPDAEAIHPLRAETVLMEGFRMVDEW----
MXAN5196 61-163 ---------AGDAGGFPLSDLIAFLSQSRWSGVVRVH----SPGGE--------RSVTLREGEVRGAS-- 70 aa GTFFL-IDQPVEDKSGHIIQLSTQSLLMDSIRKIDEMAHFR
SgnC 211-360 ----------GEIRD-NLPSLLTAFYLSRETGELGVQ----KGKVK--------KVVYFEKGTPVFAL-- 72 aa GTYVL-SFREKASAESIKLDVHPANLIVRGIKKL-------
MXAN2807 565-640 ----------GSFDELPPRELLRTLGGGHKSGRLNLR----QHTLE--------GYLHLERGRVVFAS-- 18 aa ADFQY----------------DPDALL--------------
PglH 140-237 ----------GSLADMGVVDLVQTFEIGRKTGLINIQ-----GERT--------GTVYFKDGRVIDAE-- 18 aa GQFEV---QFSALDRPERIEISTQGLLMEGMRRLDEW----
MXAN4717 146-296 ----------GALKGHPLPALFHSIYRLRRDGVLVVA----HRGLS--------RRVYFLRGGSVSYD-- 72 aa GRYAF-YAGDEFTSEVASVEVPPLAPVLDGARR--------
MXAN5052 135-233 DLKSEQQEIEGSLSQLSIPDLMQLLGMNRRSGRLTLE----RGNDR--------GEISVVEGRPVNAK-- 18 aa GTFTF---SPGGNTARPRINRGMDDALLEGMRQSDEV----
SgmC 243-377 ----------GQLEQLSPIRLYGRIAAREQTGLLSLT----LADRV--------VQIHFRKGNPEFVD-- 72 aa GTFTF-ELKDLSSHKAMP-----------------------
MXAN2001 136-238 ----------GKIEEIPLPDLLQLFHTSKKNGVLVVQ----RSDQE--------GRIYLRQGRVYYAV-- 21 aa GDFEL--RPAENQEFMVELDSSTEALLMDALRQLDEI----
MXAN2693 4-157 ---------HGDLFSYPLPEFLQWLDSSRKTGTLQLS----WEAGE--------RKLFLLSGQVGATA-- 70 aa GTFHWTEDADRSGEDWVPSDMGIRELLFESLRWVDEQ----
MXAN3843 25-161 ----------G------------------VEGVLSVE----RGAVR--------RCFHVKDGYLVGES-- 72 aa GEVGF-TPGLPPSARAIGLKLSLSTLHRDAVSRQREWS---
MXAN4965 58-208 ---------AGSLRTLSVEEVFAHVLSGIRSGLLAVQ----HATGR--------RTVSFRDGQVVFAT-- 71 aa GSFVF-VEGPAPMADVVKLPERTRDLVLTGIKRA-------
C
PatA 58-141 ERMFEPLYRHLGNLSPQIATLPKEINEQLRAIFETGIENQAIPNPDYLAICWLV--NQKYISSSQAAVLIEQLALEVVESFLMLEE
PilG 63-136 DCGNLR---RLQDYL-RHHDIAIP-------LGEMELESLALNHIPEYACLWQLLSKNI-LTPAQAHRIVLGMVQEVLFDVLSLRQ
PixE 65-131 NGCSERLNYLIGSTLRQKGIELPS-------RIAD--------DYIFLSGLWK---RDV-FSFQQTRSILTQASQEALVQVLSLPK
PixG 70-142 RRQIAS---YLPPIAANLASVQTD-------LASIDPQDLQICWEYQLLCHWV---AQQKVTREQAARLIRATVVEVLFDITQSME
LsiR 54-116 VGGMQRVRYLLGNYLNENKISLPS-------QISD--------DYKYICDLWK---QEL-ISFQQTRSILTQFTQEALVHFLSIPM
MXAN1145 60-131 SNLLHE---TLGKYLVEKGKLSET-------DYQKALAESISAEVPLSGLLVQ---KGL-ISPFDLYKQLQANLAHKLLDCFRWVD
MXAN3211 51-122 SNQPRE---FFGQFLINMGHLTED-------QLEKAFSTQAQTRIFLGKILVM---TGL-VPEATVRGTLSHKFREMILDAFHWED
MXAN4438 260-331 SNLAAE---RFGRFCVRQGVLPEA-------RLAEVAAFAKERGLRTGEAMLR---MGL-MDAAQREQLLVEQVKEIIWSTFTWKE
MXAN4739 53-124 TRKRKE---LIGAMLVRSELITET-------QLEAALETQRRTLKRLGDVLVS---SQA-LTAERFQAMMQLQATETLYRLFTWKS
MXAN5196 108-177 SDDPAD---RLGEVLVRMGYVERA-------QVEAALREQPPS--KVGRSLVE---KGL-LKSHDLFKCVTHQVSEIFHAIVLCRE
SgnC 256-327 SNLLAD---RFGQFLVRVGKIKPE-------QLQDASAVAAQSNRRTGDVLVE---RGL-LKDTERLYYVGQQVKAVIYSLFAWDE
MXAN2807 611-628 --------------------------------------------------------------------FGGHSGEPALQALLKLKQ
PglH 185-202 --------------------------------------------------------------------LGRLKGENAFYRMLNTFE
MXAN4717 192-263 STAKAD---SLPGYLLARNVLNPQ-------QAQRVTEALD-SGLRIGAALAD---AGVEAAGEELLQLLRDYNRDRVERVLGMRE
MXAN5052 191-208 --------------------------------------------------------------------LGRVEGEKALFRLLAWVD
SgmC 289-360 SSHPEE---ALGPSLVAARLLTPE-------QLQRAEPTLERFGGDLLTALFG---LGL-LQPATAFAILAQRAGGILSRGLRAET
MXAN2001 182-202 ----------------------------------------------IGE-------------------NHNLGPQKSFNRIITWEE
MXAN2693 51-120 AEGLRG---RVARLLTLSKLASGTKVLAGFDELARTPDVDAAFDIHGIQARWI-------------RDLGREELFAAMTDLTIAGR
MXAN3843 53-124 SNDPRE---HLAQILVNLRILDAP-------RAAAAFEAAEGAGMPYGTFLVQ---RCF-VELPRLIEALEHKARESLFDCYAWES
MXAN4965 105-175 STERWE---RLGAALLRLGLLTQA-------QLTQALSRVTPS-RRIGQVLTS---EGL-VSEANLYSAMTYVVREVVLSLFELED
D
α1 α2 α3 α4
RLGxxLVxxGIVxxxxLxxxLxxQxxxxxRLGxxLIxxGFLxxxxLxxxLxxQ
*Vc*MshE 9-63 RLGDLLVEEGIVSEAQLEQALNAQKNTGRRLGDTLISLGFLSETQLLNFLAQQL
*Pa*HplR 19-73 PLGQRLLERGLVSGQELERALDLQRRLGGRLGGILVRSGAISENTLMQVLAEQL
MXAN1145 66-120 TLGKYLVEKGKLSETDYQKALAESISAEVPLSGLLVQKGLISPFDLYKQLQANL
MXAN3211 57-111 FFGQFLINMGHLTEDQLEKAFSTQAQTRIFLGKILVMTGLVPEATVRGTLSHKF
MXAN4438 266-320 RFGRFCVRQGVLPEARLAEVAAFAKERGLRTGEAMLRMGLMDAAQREQLLVEQV
MXAN4739 59-113 LIGAMLVRSELITETQLEAALETQRRTLKRLGDVLVSSQALTAERFQAMMQLQA
MXAN5196 114-168 RLGEVLVRMGYVERAQVEAALREQPPS--KVGRSLVEKGLLKSHDLFKCVTHQV
SgnC 262-316 RFGQFLVRVGKIKPEQLQDASAVAAQSNRRTGDVLVERGLLKDTERLYYVGQQV
*
E
* * *
SgnC 3-71 PRILVVDDNQELLSLLTQLFEEAGYEVI-GASRGKQAVELAKAQPPAAAVLDILLPDMMGYHLADALRKD
CheY 7-75 -KFLVVDDFSTMRRIVRNLLKELGFNNVEEAEDGVDALNKLQAGGYGFVISDWNMPNMDGLELLKTIRAD
OmpR 6-74 -KILVVDDDMRLRALLERYLTEQGFQVR-SVANAEQMDRLLTRESFHLMVLDLMLPGEDGLSICRRLRSQ
NtcR 5-72 -IVWVVDDDSSIRWVLERALAGAGLTCT-TFENGAEVLEALASKTPDVLLSDIRMPGMDGLALLKQIKQR
CtrA 2-69 -RVLLIEDDSATAQTIELMLKSEGFNVY-TTDLGEEGVDLGKIYDYDLILLDLNLPDMSGIDVLRTLRVA
* * *
SgnC 72-116 N--PQLPLLFITGVFKGGKHAVEARTKYQAAGYFEKPFEAQKLLEAM----
CheY 76-124 GAMSALPVLMVTAEAK--KENIIAAAQAGASGYVVKPFTAATLEEKLNKIF
OmpR 75-120 S--NPMPIIMVTAKGE--EVDRIVGLEIGADDYIPKPFNPRELLARIRAVL
NtcR 73-119 H--PMLPVIIMTAHSD--LDAAVSAYQQGAFDYLPKPFDIDEAVALVERAI
CtrA 70-116 K--INTPIMILSGSSE--IDTKVKTFAGGADDYMTKPFHKDEMIARIHAVV

<u>Fig. S1. Sequence analysis of *M. xanthus* proteins containing a PATAN domain.</u>

(A) Alphafold2 structural model of the PATAN domain of the PatA of *Anabaena* sp PCC7120. Left and middle panels, pLDDT and pAE plots, respectively, for the best-ranked Alphafold2 model of the full-length *Anabaena* sp PCC7120 PatA protein (UniProt accession no. P39048). Right panel, PATAN domain (marked with stippled lines in the plots) of the structural model of the full-length protein. The conserved secondary structural elements of the PATAN domain are marked in orange and the α-clip insertion in green.

(B) Sequence alignment of the structurally conserved part of the PATAN domains of the 15 *M. xanthus* PATAN domain-containing proteins, PatA of *Anabaena* PCC 7120 and the *Synechocystis* sp. PCC6803 proteins PilG (UniProt accession no. P73005), PixE (UniProt accession no. P74294), PixG (UniProt accession no. Q55448), and LsiR (UniProt accession no. P73365). The conserved secondary structural elements of the PATAN domain are based on PatA from *Anabaena* sp PCC7120 and marked in orange, the α-clip insertion is marked in green.

(C) Sequence alignment of the α-clip insertions of the 15 *M. xanthus* PATAN domain-containing proteins, PatA of *Anabaena* PCC 7120, and the *Synechocystis* sp. PCC6803 proteins PilG, PixE, PixG, and LsiR.

(D) Sequence alignment of the α-clip insertions of the six *M. xanthus* PATAN domain-containing proteins with the MshEN_N domain of MshE of *Vibrio cholerae* and HplR of *Pseudomonas aeruginosa* (1-3). Above the alignment, the 53-residue MshEN_N domain with conserved residues and residues important for c-di-GMP binding is shown (1, 2). Secondary structural elements marked in green are based on the solved structure of the MshEN_N domain of MshE of *V. cholerae* (2). The red asterisk marks Gly264 in SgnC, which was substituted to Ile to generate the $SgnC^{G264I}$ variant. Of note, MXAN1145 lacks a Gly residue in the α3-helix, which was shown to be essential for c-di-GMP binding (2).

(E) Sequence alignment of receiver domain of SgnC with receiver domains of CheY of *Escherichia coli* (UniProt accession no. P0AE67), OmpR of *E. coli* (UniProt accession no. P0AA16), NtcR of *E. coli* (UniProt accession no. P0AFB8) and CtrA of *Caulobacter crescentus* (UniProt accession no. B8H358). Residues important for phosphorylation (4) are marked with red asterisks and the phosphorylatable Asp residue with a black asterisk.

(B-E) For all alignments, 100% conservation of amino acid residues with similar physical and chemical properties are shaded in black, 80% conservation in dark grey, and 60% conservation on light grey. The numbers on the left indicate the start and end positions of the protein sequences in the full-length proteins.

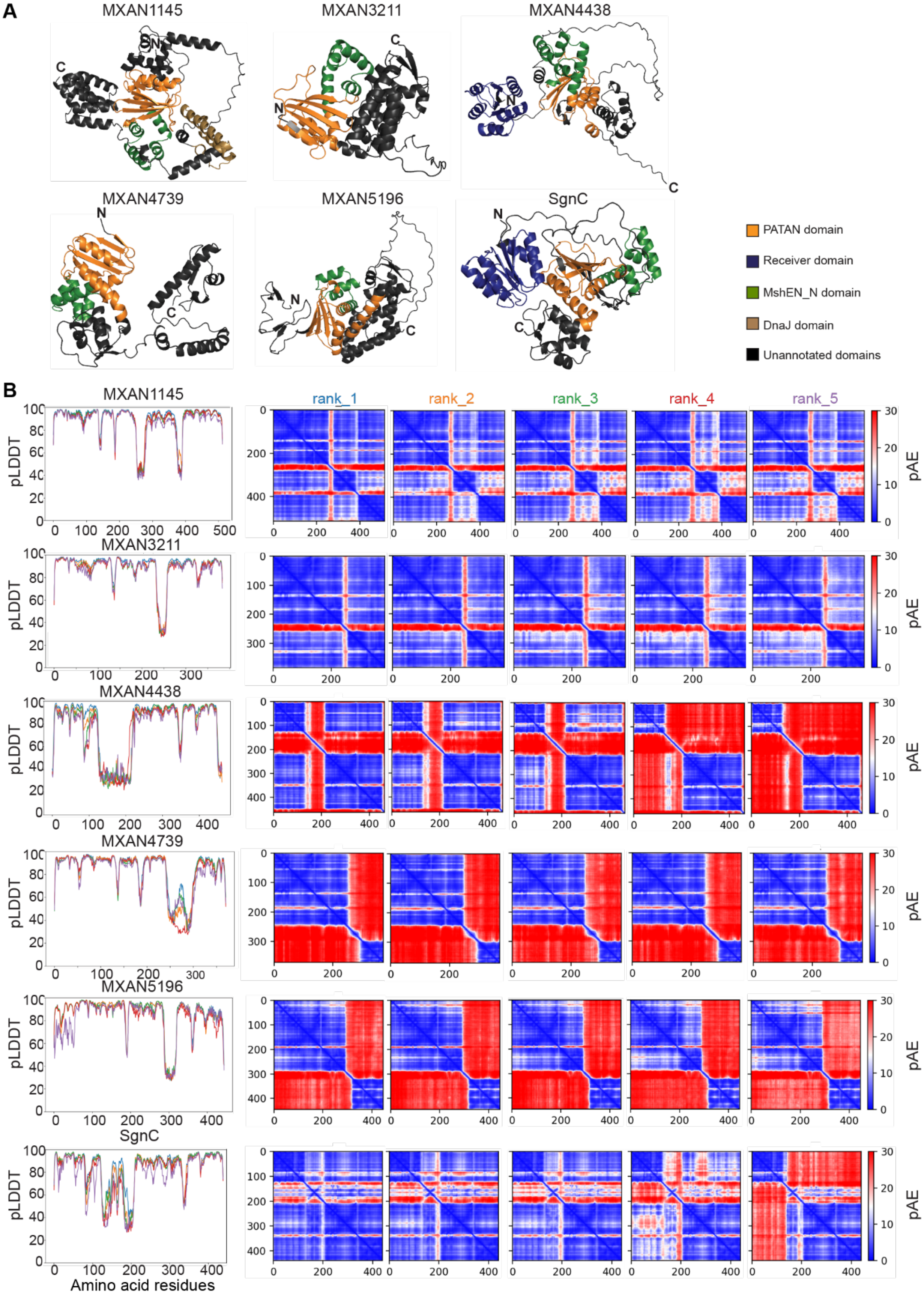

A
MXAN1145
N
C
MXAN3211
N
C
MXAN4438
N
C
MXAN4739
N
C
MXAN5196
N
C
SgnC
N
C
PATAN domain
Receiver domain
MshEN_N domain
DnaJ domain
Unannotated domains
B
rank_1
rank_2
rank_3
rank_4
rank_5
MXAN1145
pLDDT
0 20 40 60 80 100
0 100 200 300 400 500
0 200 400
pAE
0 10 20 30
MXAN3211
pLDDT
0 20 40 60 80 100
0 100 200 300
0 100 200 300
0 200
pAE
0 10 20 30
MXAN4438
pLDDT
0 20 40 60 80 100
0 100 200 300 400
0 100 200 300 400
0 200 400
pAE
0 10 20 30
MXAN4739
pLDDT
0 20 40 60 80 100
0 100 200 300
0 100 200 300
0 200
pAE
0 10 20 30
MXAN5196
pLDDT
0 20 40 60 80 100
0 100 200 300 400
0 100 200 300 400
0 200 400
pAE
0 10 20 30
SgnC
pLDDT
0 20 40 60 80 100
0 100 200 300 400
0 100 200 300 400
0 200 400
pAE
0 10 20 30
Amino acid residues

Fig. S2. Alphafold2 structural models of the six full-length *M. xanthus* PATAN domain-containing proteins with a MshEN_N domain in the α-clip insertion.

(A) The AlphaFold2 rank 1 model of the indicated full-length proteins. Structured parts of the models are colored according to the domain annotation on the right.

(B) pLDDT and pAE plots for the five best-ranked AlphaFold2 models of the indicated proteins.

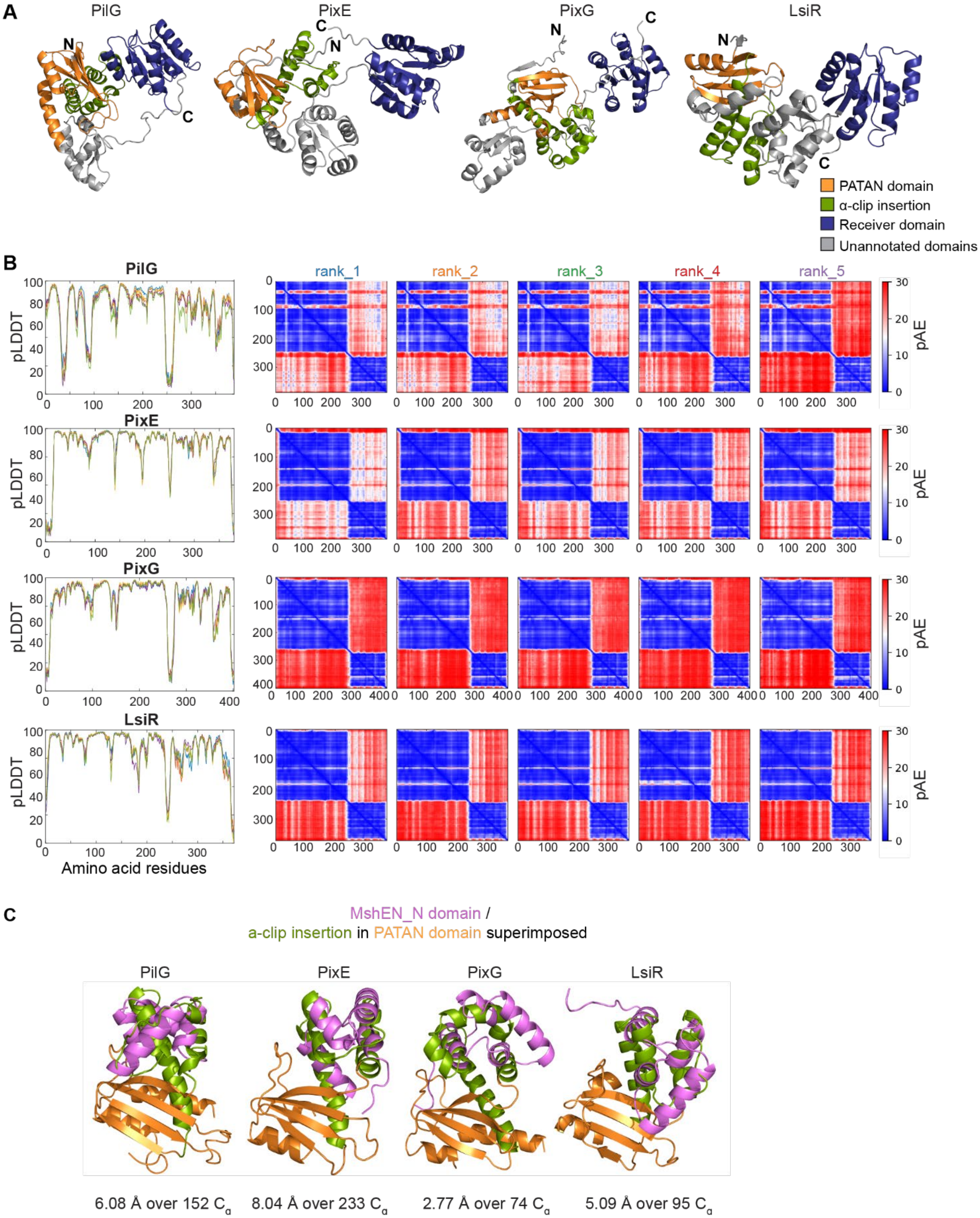

Fig S3. Alphafold2 structural models of full-length PilG, PixE, PixG and LsiR of *Synechocystis* sp. PCC6803

(A) The AlphaFold2 rank 1 model of the indicated full-length proteins. Structured parts of the models are colored according to the domain annotation included on the right.

(B) pLDDT and pAE plots for the five best-ranked AlphaFold2 models of the indicated proteins.

(C) Structural alignment of the α-clip insertions in the indicated PATAN domain-containing proteins with the solved structure of the MshEN_N domain of *V. cholerae* (2). The MshEN_N domain of *V. cholerae* is in purple, the α-clip insertions in green, and the PATAN domains in orange. The root mean square deviation (RMSD) of the alignment over the indicated $C_α$ is indicated below for individual alignments. The PATAN domains were excised from the AlphaFold2 models of the full-length proteins in (A).

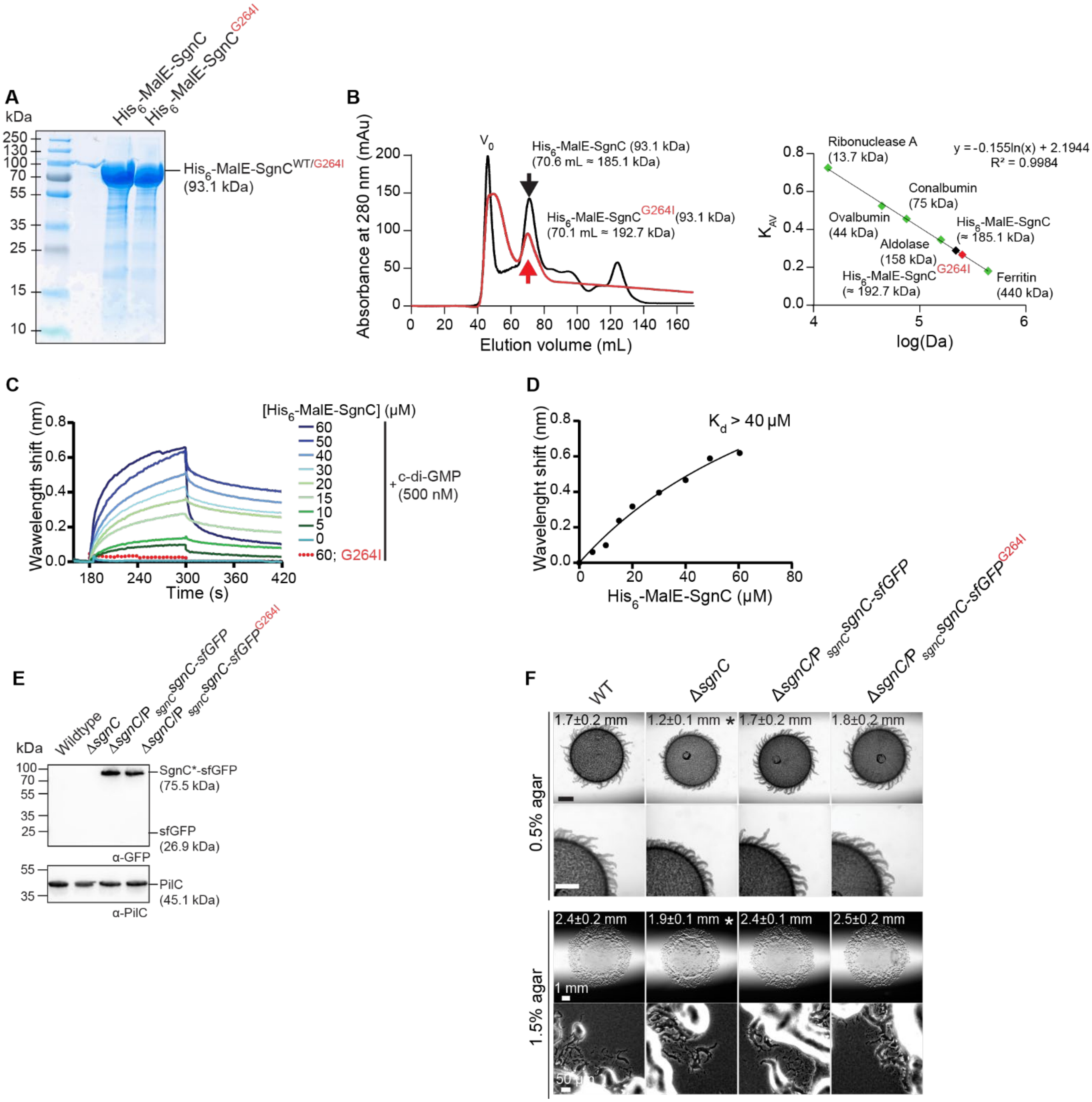

<u>Fig. S4. SgnC binds c-di-GMP using its MshEN_N domain but binding is not important SgnC function in motility.</u>

(A) Purified $His_6$-MalE-SgnC and $His_6$-MalE-Sgn$C^{G264I}$. 30 µg of purified protein was loaded and separated by SDS-PAGE, and then stained with Coomassie blue. Calculated molecular weights of monomeric proteins are indicated. Molecular size markers are indicated on the left.

(B) Size exclusion chromatography (SEC) of $His_6$-MalE-SgnC and $His_6$-MalE-Sgn$C^{G264I}$. Left, elution profiles of the two proteins. $V_o$ void volume, black and red arrows, the elution volumes $His_6$-MalE-SgnC and $His_6$-MalE-Sgn$C^{G264I}$, respectively, with the corresponding calculated molecular weight based on the calibration curve on the right. Right, calibration curve of SEC column. Molecular weight standards, including their molecular mass are indicated with green dots; $His_6$-MalE-SgnC and $His_6$-MalE-$SgnC^{G264I}$ in black and red dots, respectively.

(C) Bio-Layer Interferometric analysis of the binding kinetics of SgnC variants to c-di-GMP. Streptavidin-coated sensors were loaded with 500 nM biotinylated c-di-GMP and probed with the indicated concentrations of $His_6$-MalE-SgnC and $His_6$-MalE-$SgnC^{G264I}$. The interaction kinetics were followed by monitoring the wavelength shifts during the association and dissociation of the analyte.

(D) Determination of $K_D$ of $His_6$-MalE-SgnC for c-di-GMP. The plot shows the equilibrium levels measured at the indicated protein concentrations. The data were fitted to a non-cooperative one-site specific-binding model.

(E) Immunoblot to assess the abundance of SgnC-sfGFP variants. Protein from total cell extracts of $10^8$ cells from exponentially growing suspension cultures of the indicated strains was separated by SDS-PAGE and probed with α-GFP antibodies (top) and after stripping with α-PilC antibodies as a loading control (bottom).

(F) Colony-based assays for T4aP-dependent motility and gliding. T4aP-dependent motility and gliding were analyzed on 0.5% and 1.5% agar supplemented with 0.5% CTT broth, respectively. Numbers indicate the mean increase in colony radius ± STDEV after 24 h ($n=3$ biological replicates). * $P<0.05$, two-tailed Student’s *t*-test for samples with equal variances compared to WT. Scale bars, 1 mm (images from 0.5% agar) and 1 mm and 50μm (images from 1.5% agar upper and lower rows, respectively).

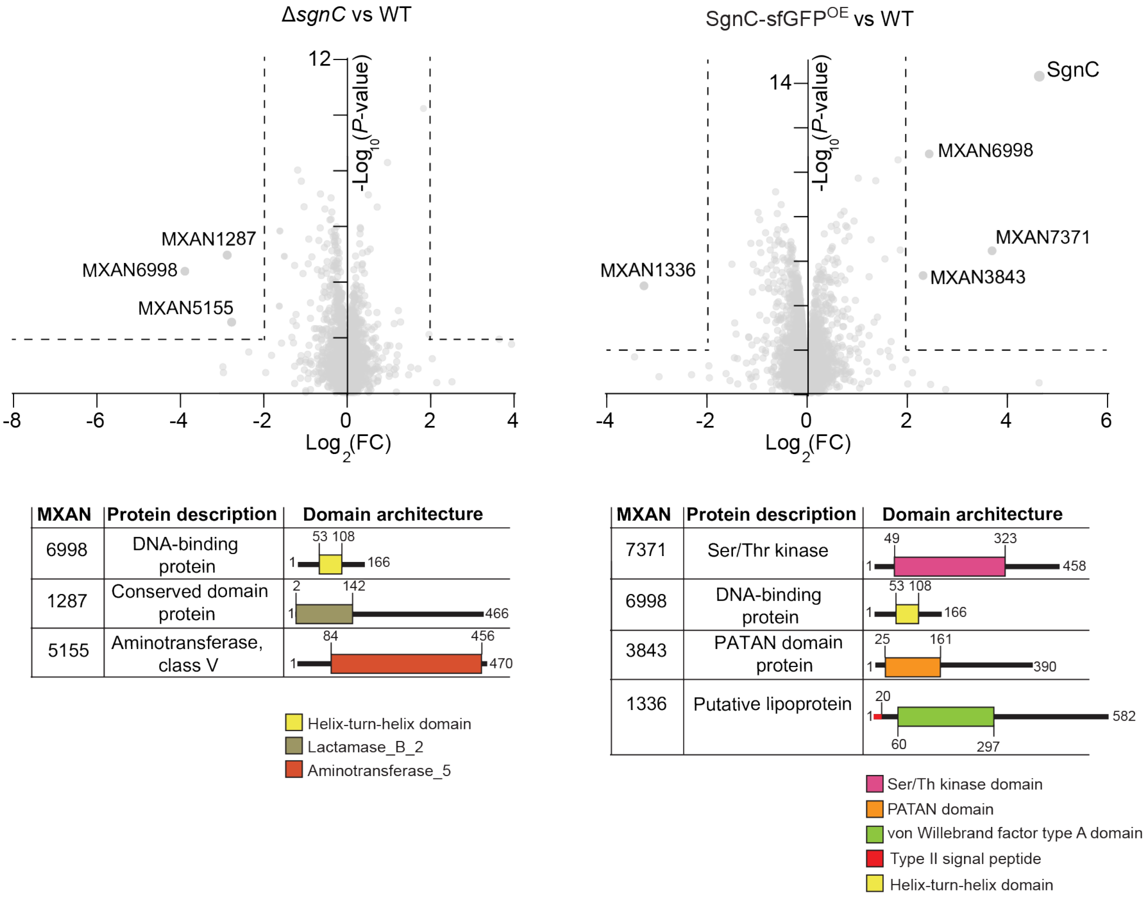

| MXAN | Protein description | Domain architecture |
| --- | --- | --- |
| 6998 | DNA-binding protein | 1 53 108 166 |
| 1287 | Conserved domain protein | 1 2 142 466 |
| 5155 | Aminotransferase, class V | 1 84 456 470 |

| MXAN | Protein description | Domain architecture |
| --- | --- | --- |
| 7371 | Ser/Thr kinase | 1 49 323 458 |
| 6998 | DNA-binding protein | 1 53 108 166 |
| 3843 | PATAN domain protein | 1 25 161 390 |
| 1336 | Putative lipoprotein | 1 20 60 297 582 |

Fig S5. Lack of SgnC or overexpression of SgnC does not alter the abundance of proteins related to motility and its regulation.

Volcano plots showing differential abundance of proteins in the Δ*sgnC* and SgnC-sfGFP$^{OE}$ strains compared to WT. For all three strains, samples were prepared from $n$=4 biological replicates from cells grown on 1.5% agar supplemented with 1% CTT broth. X-axis, $\log_2$ (FC) of proteins in experimental sample over WT; Y-axis, -Log$_{10}$ (*P*-value). Data points represent the means of the $n$=4 biological replicates. Significance thresholds ($\log_2$ (FC) of ≥ 2.0 (4.0-fold increase) or ≤-2.0 (4.0-fold decrease) in protein abundance and a -Log$_{10}$ (*P*-value) ≥2.0 (*P*-value ≤0.01)) are indicated by stippled lines. Below, architecture and description of differentially accumulating proteins.

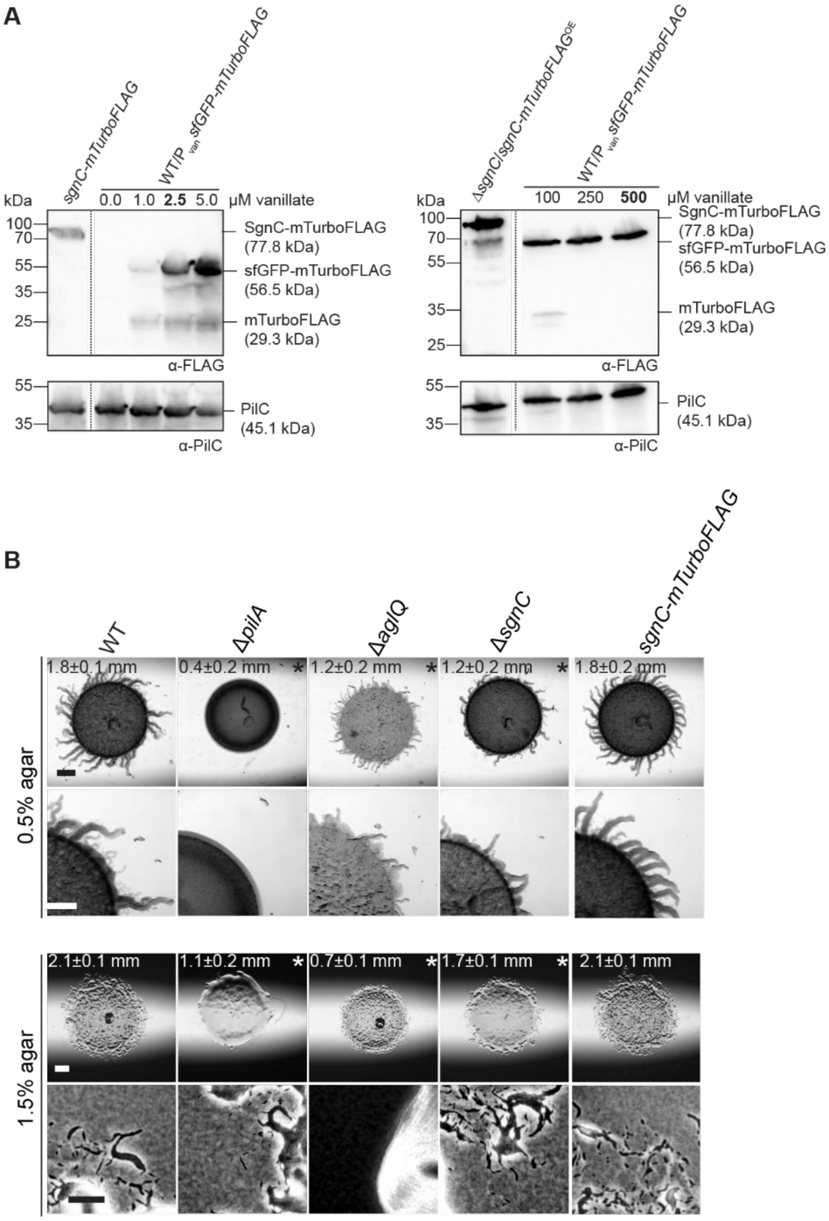

Fig. S6. SgnC-miniTurboFLAG is fully functional.

(A) Immunoblots to assess the abundance of SgnC-mTurboFLAG. Protein from total cell extracts of $10^8$ cells from exponentially growing suspension cultures was separated by SDS-PAGE and probed with α-FLAG antibodies (top) and after stripping with α-PilC antibodies as a loading control (bottom). In the *sgnC-mTurboFLAG*$^{OE}$ strain, *sgnC-mTurboFLAG* was expressed from the *pilA* promoter. Vanillate was added at the indicated concentrations to induce the expression of *sfGFP-mTurboFLAG.* For the proximity labeling experiments, vanillate was added to a final concentration of 2.5µM and 500µM to accomplish a level of accumulation of *s*fGFP-mTurboFLAG similar to that of SgnC-miniTurboFLAG when expressed from the native locus and overexpressed, respectively. Samples in the left blot were separated on the same SDS-PAGE gel and analyzed on the same blot; the gap between lanes indicates lanes deleted for presentation purposes. Similarly, samples in the right blot were separated on the SDS-PAGE gel and analyzed on the same blot; the gap between lanes indicates lanes deleted for presentation purposes.

(B) Colony-based assays for T4aP-dependent motility and gliding. T4aP-dependent motility and gliding were analyzed on 0.5% and 1.5% agar supplemented with 0.5% CTT broth, respectively. Numbers indicate the mean increase in colony radius ± STDEV at 24 h ($n=3$ biological replicates). * $P<0.05$, two-tailed Student’s *t*-test for samples with equal variances compared to wildtype. Scale bars, 1 mm (images from 0.5% agar) and 1 mm and 50µm (images from 1.5% agar upper and lower rows, respectively).

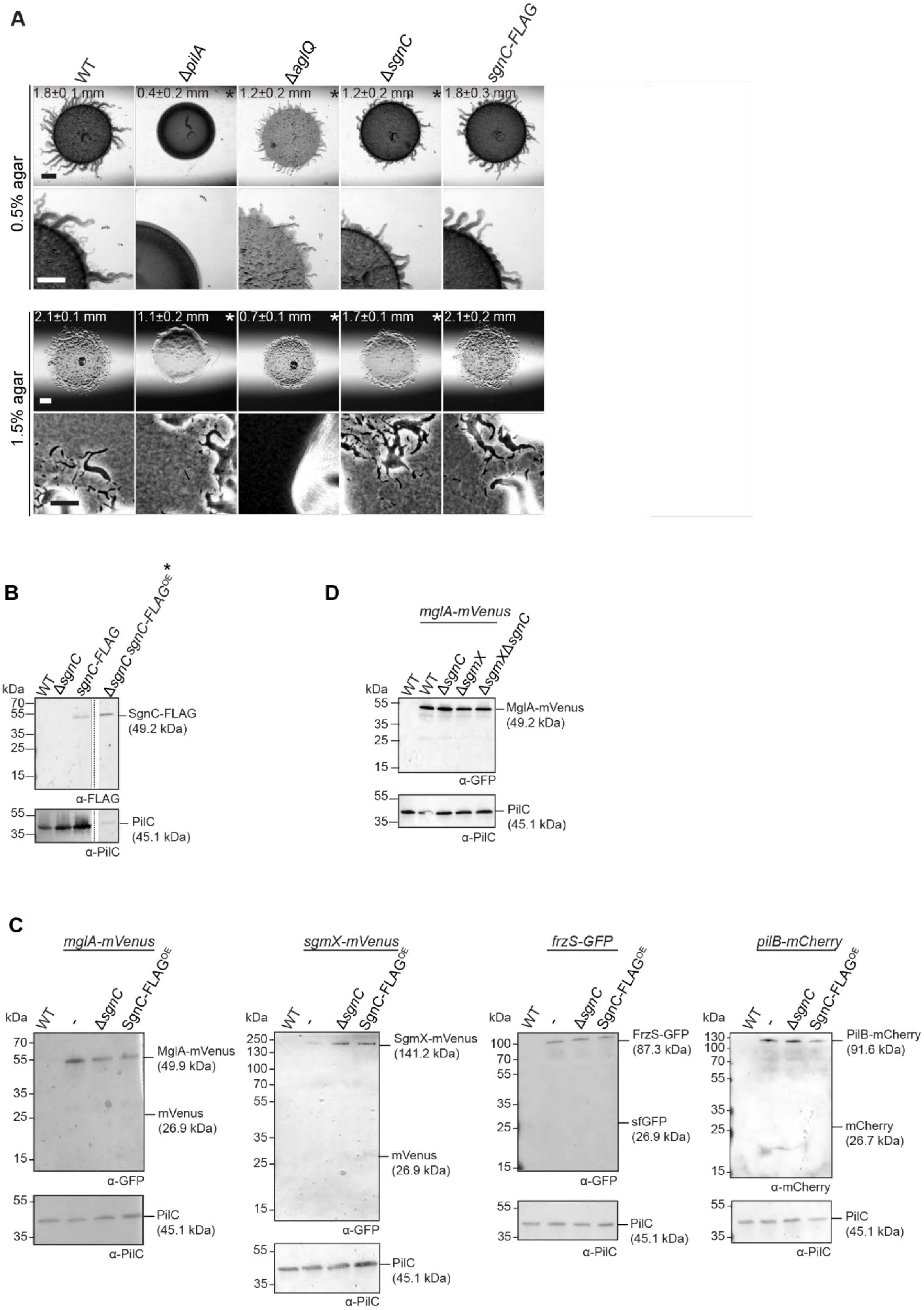

A
WT
ΔpilA
ΔaglQ
ΔsgnC
sgnC-FLAG
0.5% agar
1.8±0.1 mm
0.4±0.2 mm *
1.2±0.2 mm *
1.2±0.2 mm *
1.8±0.3 mm
1.5% agar
2.1±0.1 mm
1.1±0.2 mm *
0.7±0.1 mm *
1.7±0.1 mm *
2.1±0.2 mm
B
kDa
WT
ΔsgnC
sgnC-FLAG
ΔsgnC sgnC-FLAG$^{OE}$ *
70
55
35
25
15
SgnC-FLAG
(49.2 kDa)
α-FLAG
55
35
PilC
(45.1 kDa)
α-PilC
D
mglA-mVenus
kDa
WT
WT
ΔsgnC
ΔsgmX
ΔsgmXΔsgnC
55
35
25
15
MglA-mVenus
(49.2 kDa)
α-GFP
55
35
PilC
(45.1 kDa)
α-PilC
C
mglA-mVenus
kDa
WT
-
ΔsgnC
SgnC-FLAG$^{OE}$
70
55
35
25
15
MglA-mVenus
(49.9 kDa)
mVenus
(26.9 kDa)
α-GFP
55
35
PilC
(45.1 kDa)
α-PilC
sgmX-mVenus
kDa
WT
-
ΔsgnC
SgnC-FLAG$^{OE}$
250
130
100
70
55
35
25
15
SgmX-mVenus
(141.2 kDa)
mVenus
(26.9 kDa)
α-GFP
55
35
PilC
(45.1 kDa)
α-PilC
frzS-GFP
kDa
WT
-
ΔsgnC
SgnC-FLAG$^{OE}$
100
70
55
35
25
15
FrzS-GFP
(87.3 kDa)
sfGFP
(26.9 kDa)
α-GFP
55
35
PilC
(45.1 kDa)
α-PilC
pilB-mCherry
kDa
WT
-
ΔsgnC
SgnC-FLAG$^{OE}$
130
100
70
55
35
25
15
PilB-mCherry
(91.6 kDa)
mCherry
(26.7 kDa)
α-mCherry
55
35
PilC
(45.1 kDa)
α-PilC

<u>Fig S7. SgnC-FLAG is fully functional.</u>

(A) Colony-based assays for T4aP-dependent motility and gliding. T4aP-dependent motility and gliding were analyzed on 0.5% and 1.5% agar supplemented with 0.5% CTT broth, respectively. Numbers indicate the mean increase in colony radius ± STDEV after 24 hrs ($n=3$ biological replicates). * $P<0.05$, two-tailed Student’s *t*-test for samples with equal variances compared to wildtype. Scale bars, 1 mm (images from 0.5% agar) and 1 mm and 50µm (images from 1.5% agar upper and lower rows, respectively). Note that the samples for WT, the Δ*pilA* mutant, the Δ*aglQ* mutant and the Δ*sgnC* mutant are the same as in Fig. S6B.

(B) Immunoblot to assess the abundance of SgnC-FLAG. Protein from total cell extracts of $10^8$ cells from exponentially growing suspension cultures of the indicated strains was separated by SDS-PAGE and probed with α-FLAG antibodies (top) and after stripping with α-PilC antibodies as a loading control (bottom). *, the sample was diluted 1:50 in before loading. All samples were separated on the same SDS-PAGE gel and analyzed on the same blot; the gap between lanes indicates lanes deleted for presentation purposes. In the SgnC-$FLAG^{OE}$ strain, *sgnC-FLAG* was expressed from the $P_{pilA}$ from a plasmid integrated in a single copy at the Mx8 *attB* site.

(C) Immunoblots to assess the abundance of MglA-mVenus, SgmX-mVenus, FrzS-GFP, and PilB-mCherry. Protein from total cell extracts of $10^8$ cells from exponentially growing suspension cultures of the indicated strains was separated by SDS-PAGE and probed with α-GFP or α-mCherry antibodies (top) and after stripping with α-PilC antibodies as a loading control (bottom). All fusion proteins were synthesized from their native locus. The *sgnC*-$FLAG^{OE}$ strains all contained the Δ*sgnC* mutation.

(D) Immunoblots to assess the abundance of MglA-mVenus. Protein from total cell extracts of $10^8$ cells of the indicated strains was separated by SDS-PAGE and probed with α-GFP antibodies (top) and after stripping with α-PilC antibodies as a loading control (bottom).

**Table S1.** Proteins enriched in proximity labeling experiments with SgnC-mTurboFLAG [1]

| **SgnC-mTurboFLAG** | | | | | **SgnC-mTurboFLAG$^{OE}$** | | | | |
|---|---|---|---|---|---|---|---|---|---|
| # | MXAN locus tag | Gene name | $Log_2$ (FC) [2] | -Log10 (*P*-value) | # | MXAN locus tag | Gene name | $Log_2$ (FC) [2] | $-Log_{10}$ (*P*-value) |
| 0 | 6627 | SgnC | 6.4 | 3.4 | 0 | 6627 | SgnC | 12.6 | 5.0 |
| 1 | 2993 | | 5.0 | 5.9 | 1 | 4292 | | 6.4 | 3.4 |
| 2 | 4737 | | 4.3 | 3.7 | 2 | 4303 | | 4.9 | 4.2 |
| 3 | 5766 | SgmX | 3.6 | 3.8 | 3 | 1092 | | 4.7 | 3.7 |
| 4 | 1142 | | 2.9 | 3.7 | 4 | 4291 | | 3.8 | 3.5 |
| 5 | 1318 | | 2.2 | 3.3 | 5 | 4082 | | 3.7 | 3.7 |
| 6 | 3682 | | 1.9 | 3.5 | 6 | 4737 | | 3.6 | 4.7 |
| 7 | 4149 | FrzS | 1.8 | 3.7 | 7 | 1990 | | 3.6 | 4.8 |
| 8 | 0371 | SopA | 1.6 | 2.9 | 8 | 4298 | | 3.5 | 3.6 |
| 9 | 6705 | PilT5 | 1.1 | 2.5 | 9 | 2993 | | 3.4 | 3.4 |
| | 6692 | DifE | -0.4 | 0.2 | 10 | 4370 | | 3.4 | 5.8 |
| | 1926 | MglB | ND | NA | 11 | 5766 | SgmX | 3.3 | 4.3 |
| | 2911 | AglZ | ND | NA | 12 | 3850 | | 3.1 | 4.1 |
| | 5788 | PilB | 0.2 | 0.4 | 13 | 3083 | | 3.0 | 4.1 |
| | 4635 | BacP | -2.8 | 2.5 | 14 | 4627 | | 3.0 | 2.8 |
| | | | | | 15 | 1386 | | 2.9 | 2.0 |
| | | | | | 16 | 4804 | | 2.9 | 2.2 |
| | | | | | 17 | 4305 | | 2.8 | 4.6 |
| | | | | | 18 | 6692 | DifE | 2.5 | 2.1 |
| | | | | | 19 | 3596 | | 2.5 | 3.3 |
| | | | | | 20 | 0655 | | 2.5 | 3.8 |
| | | | | | 21 | 6046 | | 2.5 | 3.7 |
| | | | | | 22 | 0089 | | 2.3 | 3.4 |
| | | | | | 23 | 7025 | | 2.3 | 3.0 |
| | | | | | 24 | 3833 | | 2.2 | 2.1 |
| | | | | | 25 | 4300 | | 2.1 | 4.3 |
| | | | | | 26 | 2924 | | 2.1 | 3.2 |
| | | | | | 27 | 0029 | | 2.0 | 3.2 |
| | | | | | 28 | 6605 | | 2.0 | 3.0 |
| | | | | | 29 | 6310 | | 1.9 | 3.0 |
| | | | | | 30 | 5597 | FtsZ | 1.9 | 2.5 |
| | | | | | 31 | 4635 | BacP | 1.9 | 2.0 |
| | | | | | 32 | 1142 | | 1.8 | 2.2 |
| | | | | | 33 | 4841 | | 1.7 | 2.7 |
| | | | | | 34 | 1285 | | 1.7 | 3.8 |
| | | | | | 35 | 2570 | | 1.7 | 2.6 |
| | | | | | 36 | 4149 | FrzS | 1.6 | 4.1 |
| | | | | | 37 | 3966 | | 1.6 | 2.5 |
| | | | | | 38 | 4047 | | 1.6 | 3.9 |
| | | | | | 39 | 4299 | | 1.6 | 3.6 |
| | | | | | 40 | 4293 | | 1.6 | 3.6 |
| | | | | | 41 | 4289 | | 1.6 | 2.8 |
| | | | | | 42 | 2694 | | 1.6 | 2.8 |
| | | | | | 43 | 0371 | SopA | 1.6 | 3.1 |
| | | | | | 44 | 4294 | | 1.6 | 3.7 |
| | | | | | 45 | 5788 | PilB | 1.6 | 4.0 |
| | | | | | 46 | 3761 | | 1.5 | 3.1 |
| | | | | | 47 | 1571 | | 1.5 | 2.0 |
| | | | | | 48 | 4297 | | 1.5 | 3.3 |
| | | | | | 49 | 1926 | MglB | 1.4 | 2.1 |
| | | | | | 50 | 2177 | | 1.4 | 3.2 |
| | | | | | 51 | 1995 | | 1.4 | 3.5 |
| | | | | | 52 | 0776 | | 1.3 | 2.9 |
| | | | | | 53 | 5642 | | 1.2 | 2.1 |
| | | | | | 54 | 5048 | | 1.2 | 2.8 |
| | | | | | 55 | 0658 | | 1.2 | 3.1 |
| | | | | | 56 | 3986 | | 1.2 | 2.9 |
| | | | | | 57 | 2490 | | 1.2 | 2.8 |
| | | | | | 58 | 3383 | | 1.2 | 2.9 |
| | | | | | 59 | 0863 | | 1.1 | 2.4 |

| | | | | |
|---|---|---|---|---|
| 60 | 0457 | | 1.1 | 2.2 |
| 61 | 2991 | AglZ | 1.1 | 2.4 |
| 62 | 5769 | | 1.1 | 2.1 |
| 63 | 0182 | | 1.1 | 2.1 |
| 64 | 4969 | | 1.1 | 2.5 |
| 65 | 5159 | | 1.1 | 2.4 |
| 66 | 4038 | | 1.1 | 3.0 |
| 67 | 4576 | | 1.1 | 2.9 |
| 68 | 1427 | | 1.1 | 2.7 |
| 69 | 4240 | | 1.0 | 2.6 |
| | 6705 | PilT5 | ND | NA |

[1] SgnC is marked in orange; proteins associated with T4aP-dependent motility and enriched in both experiments are marked in green; motility proteins that were only enriched in one of the strains are marked in yellow. The Log2(FC) and *P*-value indicated in grey in the strain in which the protein was not detected; other proteins enriched in both experiments are marked in blue.

[2] $Log_2$(FC) of the average intensities in the SgnC-mTurboFLAG over the average intensities in the sfGFP-mTurboFLAG samples based on $n = 4$ biological replicates

.

**Table S2**. *M. xanthus* and *E. coli* strains used in this work

| Strain | Genotype | Reference or source |
| --- | --- | --- |
| ***M. xanthus*** | | |
| DK1622 | Wildtype | (5) |
| DK10410 | Δ*pilA* (*ΔMXAN5783*) | (6) |
| SA5293 | Δ*aglQ* (*ΔMXAN6861*) | (7) |
| SA11682 | Δ*MXAN1145* | This work |
| SA11683 | Δ*MXAN3211* | This work |
| SA11653 | Δ*MXAN4438* | This work |
| SA12232 | Δ*MXAN4739* | This work |
| SA12212 | Δ*MXAN5196* | This work |
| SA11657 | Δ*sgnC* (Δ*MXAN6627*) | This work |
| SA13038 | Δ*MXAN3211* Δ*aglQ* | This work |
| SA13035 | Δ*MXAN4739* Δ*aglQ* | This work |
| SA13037 | Δ*MXAN5196* Δ*aglQ* | This work |
| SA11673 | Δ*sgnC* Δ*aglQ* | This work |
| SA13042 | Δ*MXAN3211* Δ*pilA* | This work |
| SA13036 | Δ*MXAN4739* Δ*pilA* | This work |
| SA13040 | Δ*MXAN5196* Δ*pilA* | This work |
| SA11668 | Δ*sgnC* Δ*pilA* | This work |
| SA11671 | Δ*sgnC* *attB::*pALH10 ($P_{sgnC}$ *sgnC-sfGFP*) | This work |
| SA13002 | Δ*sgnC* *attB::*pOZ43 ($P_{sgnC}$ *sgnC-sfGFP*$^{G264I}$) | This work |
| SA11674 | *sgnC-sfGFP* | This work |
| SA11699 | Δ*sgnC* *attB::*pOZ32 ($P_{pilA}$ *sgnC-sfGFP*$^{OE}$) | This work |
| SA13006 | Δ*sgnC* Δ*pilA* *attB::*pOZ32 ($P_{pilA}$ *sgnC-sfGFP*$^{OE}$) | This work |
| SA13005 | Δ*sgnC* Δ*aglQ* *attB::*pOZ32 ($P_{pilA}$ *sgnC-sfGFP*$^{OE}$) | This work |
| SA8802 | Δ*frzE* (*ΔMXAN4140*) | (8) |
| SA11672 | Δ*frzE* Δ*sgnC* | This work |
| SA10657 | *frzCD*$^{Δ6-153}$ (*MXAN4141*$^{Δ6-153}$) | This work |
| SA13008 | *frzCD*$^{Δ6-153}$ Δ*sgnC* | This work |
| SA13012 | *frzCD*$^{Δ6-153}$ Δ*sgnC* *attB::*pOZ32 ($P_{pilA}$ *sgnC-sfGFP*$^{OE}$) | This work |
| SA13009 | *sgnC-mTurboFLAG* | This work |
| SA13004 | Δ*sgnC* *attB::*pOZ41 ($P_{pilA}$ *sgnC-mTurbo*$^{OE}$FLAG) | This work |
| SA12027 | *MXAN_18-19::*pMH97 ($P_{van}$ sfGFP-miniTurboFLAG) | (9) |
| SA13022 | *sgnC-sfGFP* Δ*mglA* (*ΔMXAN1925*) | This work |
| SA13039 | *sgnC-sfGFP* Δ*frzS* (*ΔMXAN4149*) | This work |
| SA13027 | *sgnC-sfGFP* Δ*sgmX* (*ΔMXAN5766*) | This work |
| SA13051 | *sgnC-sfGFP* Δ*frzS* Δ*mglA* | This work |
| SA13031 | *sgnC-sfGFP* Δ*pilB* (*ΔMXAN5788*) | This work |
| SA11661 | *sgnC-FLAG* | This work |
| SA11666 | Δ*sgnC* *attB::*pOZ11 ($P_{pilA}$ *sgnC-FLAG*$^{OE}$) | This work |
| SA8185 | *mglA-mVenus* | (8) |
| SA13017 | *mglA-mVenus* Δ*sgnC* | This work |
| SA13028 | *mglA-mVenus* Δ*sgnC* *attB::*pOZ11 ($P_{pilA}$ *sgnC-FLAG*$^{OE}$) | This work |
| SA10337 | *mglA-mVenus* Δ*sgmX* | This work |
| SA13052 | *mglA-mVenus* Δ*sgmX*Δ*sgnC* | This work |
| SA7195 | *sgmX-mVenus* | (10) |
| SA13020 | *sgmX-mVenus* Δ*sgnC* | This work |
| SA13029 | *sgmX-mVenus* Δ*sgnC* *attB::*pOZ11 ($P_{pilA}$ *sgnC-FLAG*$^{OE}$) | This work |

| | | |
|---|---|---|
| SA9879 | *frzS-gfp* | (11) |
| SA13041 | *frzS-gfp* Δ*sgnC* | This work |
| SA13045 | *frzS-gfp* Δ*sgnC attB::*pOZ11 ($P_{pilA}$ *sgnC*-$FLAG^{OE}$) | This work |
| SA9300 | *pilB-mCherry* | (11) |
| SA13025 | *pilB-mCherry* Δ*sgnC* | This work |
| SA13030 | *pilB-mCherry* Δ*sgnC attB::*pOZ11 ($P_{pilA}$ *sgnC*-$FLAG^{OE}$) | This work |
| SA7164 | Δ*sgmX* | (10) |
| SA13054 | Δ*frzE* Δ*sgmX* | This work |
| SA9563 | $frzCD^{\Delta 6\text{-}153}$ *frzZ-mVenus* | This work |
| SA13047 | $frzCD^{\Delta 6\text{-}153}$ *frzZ-mVenus* Δ*sgnC* | This work |
| SA13053 | $frzCD^{\Delta 6\text{-}153}$ *frzZ-mVenus* Δ*sgnC attB::*pOZ11 ($P_{pilA}$ *sgnC*-$FLAG^{OE}$) | This work |
| ***E. coli*** | | |
| BTH101 | F- *cya-99 araD139 galE15 galK16 rpsL1* (StrR) *hsdR2 mcrA1 mcrB1* | Euromedex |
| NEB Turbo | F’ $proA^{+}B^{+}$ *lacIq* Δ*lacZM15/fhuA2* Δ*(lac-proAB) glnV galK16 galE15 R(zgb-210::Tn10)* TetS *endA1 thi-1* Δ*(hsdS-mcrB)5)* | New England Biolabs |
| Rosetta 2 (DE3) | F- *ompT* $hsdS_B$ ($r_B^{-}$ $m_B^{-}$) *gal dcm* (DE3) pRARE2 | Novagen/Merck |

**Table S3**. Plasmids used in this work

| Plasmid | Description | Reference or source |
| --- | --- | --- |
| pBJ114 | $Km^R$, *galK* , vector for generating in-frame deletions | (12) |
| pSW105 | *attP*, $P_{pilA}$ $Km^R$ | (13) |
| pSWU30 | *attP*, $Tet^R$ | (14) |
| pMAL-c6t | Expression vector, $P_{tac}$, $His_6$-MalE, $Amp^R$ | New England Biolabs |
| pKT25 | Vector for C-terminal fusion of genes to the T25 fragment of the *B. pertussis cyaA*; $Km^R$ | Euromedex |
| pKNT25 | Vector for N-terminal fusion of genes to the T25 fragment of the *B. pertussis cyaA*; $Km^R$ | Euromedex |
| pUT18C | Vector for C-terminal fusion of genes to the T18 fragment of the *B. pertussis cyaA*; $Km^R$ | Euromedex |
| pUT18C-Zip | BACTH control plasmid | Euromedex |
| pKT25-Zip | BACTH control plasmid | Euromedex |
| pBJΔ*aglQ* | pBJ114, in-frame deletion construct of *aglQ*, $Km^R$ | (15) |
| pMAT162 | pBJ114, in-frame deletion construct of *pilA*, $Km^R$ | (8) |
| pAP19 | pBJ114, in-frame deletion construct of *frzE*, $Km^R$ | (10) |
| pLC68 | pBJ114, *frzCD* replacement $frzCD^{\Delta 6\text{-}153}$, $Km^R$ | This work |
| pSL16 | pBJ114, in-frame deletion construct of *mglA*, $Km^R$ | (16) |
| pLC51 | pBJ114, in-frame deletion construct of *sgmX*, $Km^R$ | (10) |
| pLC152 | pBJ114, in-frame deletion construct of *frzS*, $Km^R$ | (11) |
| pMAT163 | pBJ114, in-frame deletion construct of *pilB*, $Km^R$ | (17) |
| pLC20 | pBJ114, *mglA* replacement by *mglA-mVenus*, $Km^R$ | (8) |
| pAP35 | pBJ114, *sgmX* replacement by *sgmX-mVenus,* $Km^R$ | (10) |
| pBJFG | pBJ114, *frzS* replacement by *frzS-GFP*, $Km^R$ | (18) |
| pMEM23 | pBJ114, *pilB* replacement by *pilB-mCherry*, $Km^R$ | (11) |
| pMH97 | $P_{van}$ sfGFP-miniTurboFLAG | (9) |
| pOZ20 | pMAL-c6t, $His_6$*-malE-sgnC*, $Amp^R$ | This work |
| pOZ33 | pMAL-c6t, $His_6$*-malE-*$sgnC^{G264I}$, $Amp^R$ | This work |
| pOZ2 | pBJ114, in-frame deletion construct of *MXAN4438*, $Km^R$ | This work |
| pOZ7 | pBJ114, in-frame deletion construct of *sgnC*, $Km^R$ | This work |
| pOZ24 | pBJ114, in-frame deletion construct of *MXAN3211*, $Km^R$ | This work |
| pOZ26 | pBJ114, in-frame deletion construct of *MXAN1145*, $Km^R$ | This work |
| pSD002 | pBJ114, in-frame deletion construct of *MXAN5196*, $Km^R$ | This work |
| pSD101 | pBJ114, in-frame deletion construct of *MXAN4739*, $Km^R$ | This work |
| pALH10 | pSWU30, $P_{sgnC}$ *sgnC-sfGFP* at the Mx8 *attB* site, $Tet^R$ | This work |
| pOZ14 | pBJ114, *sgnC* replacement by *sgnC-sfGFP*, $Km^R$ | This work |
| pOZ32 | pSW105, $P_{pilA}$ *sgnC-sfGFP* at the Mx8 *attB* site, $Km^R$ | This work |
| pOZ43 | pSWU30, $P_{sgnC}$ *sgnC-*$sfGFP^{G264I}$ at the Mx8 *attB* site, $Tet^R$ | This work |
| pOZ40 | pBJ114, *sgnC* replacement by *sgnC-miniTurboFLAG*, $Km^R$ | This work |
| pOZ41 | pSW105, $P_{pilA}$ *sgnC-miniTurboFLAG* at the Mx8 *attB* site, $Km^R$ | This work |

| | | |
|---|---|---|
| pOZ10 | pBJ114, *sgnC* replacement by *sgnC-FLAG*, $Km^R$ | This work |
| pOZ11 | pSW105, $P_{pilA}$ *sgnC-FLAG* at the Mx8 *attB* site, $Km^R$ | This work |
| pLC60 | pBJ114, *frzZ-mVenus* integration at *frzZ* locus, $Km^R$ | This work |
| pOZ57 | *sgnC* without a stop codon in pKNT25, $Km^R$ | This work |
| pOZ58 | *sgnC* without a stop codon in pKT25, $Km^R$ | This work |
| pOZ60 | *sgnC* without a stop codon in pUT18C, $Amp^R$ | This work |
| pDK70 | *mglA* without a stop codon in pKNT25, $Km^R$ | (10) |
| pDK56 | *mglA* without a stop codon in pKT25, $Km^R$ | (10) |
| pDK75 | *mglA* without a stop codon in pUT18C, $Amp^R$ | (10) |
| pAP31 | *sgmX* without a stop codon in pKNT25, $Km^R$ | (10) |
| pAP32 | *sgmX* without a stop codon in pKT25, $Km^R$ | (10) |
| pAP30 | *sgmX* without a stop codon in pUT18C, $Amp^R$ | (10) |
| pMO45 | *frzS* without a stop codon in pKT25, $Km^R$ | (11) |
| pMO46 | *frzS* without a stop codon in pKNT25, $Km^R$ | (11) |
| pMO48 | *frzS* without a stop codon in pUT18C, $Amp^R$ | (11) |
| pMO42 | *sopA* without a stop codon in pKNT25, $Km^R$ | (11) |
| pMO41 | *sopA* without a stop codon in pKT25, $Km^R$ | (11) |
| pMO44 | *sopA* without a stop codon in pUTC18, $Amp^R$ | (11) |
| pSC59 | *pilB* without a stop codon in pKNT25, $Km^R$ | (10) |
| pSC57 | *pilB* without a stop codon in pKT25, $Km^R$ | (10) |
| pSC70 | *pilB* without a stop codon in pUT18C, $Amp^R$ | (10) |

**Table S4**. Primers used in this work[1]

| Primer Name | Sequence |
| --- | --- |
| MXAN4438_A | GCGC**AAGCTT**CCTTGGCCAGCTCGGCCTG |
| MXAN4438_B | GCTTACAGCCCGAAGCTGGGCGCGCAGACCATAGCATCC |
| MXAN4438_C | CTATGGTCTGCGCGCCCAGCTTCGGGCTGTAAGCG |
| MXAN4438_D | GCGC**GAATTC**CCTGGACACGTCGCTGAAC |
| MXAN4438_E | GGGACGCGGCCGCACCGC |
| MXAN4438_F | GTTCCTGGAGACCCTGGGCGG |
| MXAN4438_G | GTTTCGCCCAGGAGGCCGTG |
| MXAN4438_H | CGGCGCGAGCGCGGCATG |
| MXAN6627_A | GCGC**AAGCTT**GTTGCGCAGGCACAGCTCGGCG |
| MXAN6627_B | CGGCTACCCGCGCTTGTCGATTCGGGGTGCCATCGCGGGGC |
| MXAN6627_C | GCGATGGCACCCCGAATCGACAAGCGCGGGTAGCCGCCGCG |
| MXAN6627_D | CGC**GAATTC**GATGGCGGCGATCCGCTGCTCCGC |
| MXAN6627_E | GCTTCGCACCCCGGGGCAG |
| MXAN6627_F | CGCGGCGGTCAATCAGGTCGC |
| MXAN6627_G | GCAGCTCTTCGAGGAGGCGG |
| MXAN6627_H | CGTGCTCGGGGCGGTTGGC |
| MXAN6627-FLAG_B | CTACTTGTCGTCGTCGTCCTTGTAGTCCCCGCGCTTGTCCAG |
| MXAN6627-FLAG_C | GACTACAAGGACGACGACGACAAGTAGCCGCCGCGCCGTCCG |
| MXAN6627-FLAG-XbaI | GCGC**TCTAGA**ATGGCACCCCGAATC |
| MXAN6627-FLAG-HindIII | GCGC**AAGCTT**CTACTTGTCGTCGTC |
| SgnC-sfGFP_A | CGCGC**TCTAGA**GCAGGACGTATTCACCCTGCC |
| SgnC-sfGFP_B | CGGACGGCGCGGCGGTTAGGATCCTTTGTAGAGCTC |
| SgnC-sfGFP_C | CTACAAAGGATCCTAACCGCCGCGCCGTCCGTCCC |
| SgnC-sfGFP_D | CGC**GAATTC**GATGGCGGCGATCCGCTGCTCCGC |
| SgnC-BamHI | GCGC**GGATCC**ATGGCACCCCGAA |
| SgnC-EcoRI | GCGC**GAATTC**CTACCCGCGCTT |
| MXAN3211_A | GCGC**AAGCTT**CGTCGCCAGCTCCGAGCCACTGC |
| MXAN3211_B | CCGTCAGCGCGGCGTCAGAGACAAGCCACGCATTAACCG |
| MXAN3211_C | GTTAATGCGTGGCTTGTCTCTGACGCCGCGCTGACGGAAG |
| MXAN3211_D | CGC**GAATTC**GCGCGGCCGTGGTGCTGGAGCC |
| MXAN3211_E | GGGCACCAGGTCCACGCACTG |
| MXAN3211_F | CGAGGGCTGCCGGTTCGCGC |
| MXAN3211_G | GCGTGGGGACGTGCGCAAG |
| MXAN3211_H | CAGCAGGTAGCGCTCCGGC |
| MXAN1145_A | GCGC**AAGCTT**GTGGCGGACCGCTTCACGTGGCAGGTGCTGCC |
| MXAN1145_B | GCCTAGCGCCGCCGGACCGGCGTGGGGAACATGGGCGAG |
| MXAN1145_C | GCCCATGTTCCCCACGCCGGTCCGGCGGCGCTAGGCAAG |
| MXAN1145_D | CGCG**GAATTC**CGCGGCCACGGGTGGATTCGTAGATGACCCAGTCCGC |
| MXAN1145_E | GCAACTGGCGGGCACCATC |
| MXAN1145_F | CTGGACGCGCAGCTTGGTGC |
| MXAN1145_G | GAGAGCATCTCCGCGGAGGTG |
| MXAN1145_H | GCAACTGGCGGGCACCATC |
| SgnC-XbaI | GCGC**TCTAGA**ATGGCACCCCGAATCCTCG |
| sfGFP-HindIII | GCGC**AAGCTT**TTAGGATCCTTTGTAGAGCTCATC |
| SgnC-mTurbo_A | GCGC**TCTAGA**TAACGCCTGCGCCTGTAGCCG |
| SgnC-mTurbo_B | CGCCCCCGCCCCCGCGCTTGTCCAGGATGC |
| SgnC-mTurbo_C | GACAAGCGCGGGGGCGGGGGCGGGAG |

| | |
|---|---|
| SgnC-mTurbo_D | CGCGGCGGTCACTTGTCGTCGTCGTCC |
| SgnC-mTurbo_E | GACGACAAGTGACCGCCGCGCCGTCCG |
| SgnC-mTurbo_F | GCGC**GAATTC**CTGGGGGGAGGCCGGCG |
| MXAN6627-FLAG-HindIII_new | GCGC**AAGCTT**CTACTTGTCGTCGTCGTCC |
| 6627ALH4_rev | GGAGCCGCCGCCGCCCCCGCGCTTGTCCAGGAT |
| 6627ALH6_fw | ATGC**TCTAGA**TTCATAGACGCCCAGCCG |
| SgnC_sng_A | GAACGAGGAATTGGATGAAGCGGTCCGCGAG |
| SgnC_sng_B | GGACCGCTTCATCCAATTCCTCGTTCGCGTGG |
| SgnC_BACTH-XbaI | GCGC**TCTAGA**TATGGCACCCCGAATCCTCGTCG |
| SgnC_BACTH-BamHI | GCGC**GGATCC**ACCCCGCGCTTGTCCAGG |
| HindIII_5196_A | GCC**AAGCTT**GCGCAGTTCAAGGTGGATGA |
| 5196_ovl_B | GAACATCATGTCGTCAGTCAGCCGCCCAGGCG |
| ovl_5196 C | GACATGATGTTCTTCCTGCTC |
| 5196 D_EcoRI | CAGT**GAATTC**GCCGGAATCCTTCACGTC |
| HindIII_4739_A | GCC**AAGCTT**TCCGCGGGGGCCGCGGC |
| 4739_ovl_B | GCGCAAGGGTGGGCCTTGCAGGGACATCGC |
| 4739_ovl_C | CCACCCTTGCGCTAGTCC |
| 4739_D_EcoRI | CAGT**GAATTC**GAAGACGATGTCGTGGGA |
| FrzZlast500_FW | ATCG**AAGCTT**TCCCCACCGCCGTGCCCG |
| FrzZ_RV_mVenus | GCTCACCATCTCGTTACCGGTGGGCATCA |
| DSZ48 | GGCGGCGGCGGCTCCATGAGCAAAGGAGAAGAACTTTTCAC |
| DSZ49 | ATGC**AAGCTT**TTAGGATCCTTTGTAGAGCTCATCC |
| mVenus_FW_FrzZ | GGTAACGAGATGGTGAGCAAGGGCGAG |
| mVenus rv xbaI | ATCGTCTAGATTACTTGTACAGCTCGTCCATGCCG |
| FrzZDS500_FW | ATCGTCTAGATCCCCAGGGGCCGCGTCG |
| FrzZ_D | ATCG**GAATTC**GGCCTACTACAAGCCGGTGAAGTAC |
| Frzcd_cterm_A | ATCG**AAGCTT**CGAGCACCTGCTGGGCGT |
| Frzcd_cterm_B | CAGCACCTGGGTGTCCAGGGACATGTG |
| Frzcd_cterm_C | CTGGACACCCAGGTGCTGGCGGCCTCC |
| Frzcd_cterm_D | ATCG**GAATTC**GCGGCGCCGGCCGCG |
| BACTHFrzZfw | ATCGG**TCTAGA**GATGTCGCGCGTACTGGTCATTGA |
| BACTHFrzZrv | ATCGG**GAATTC**GACTCGTTACCGGTGGGCATCAGCT |
| BACTHFrzZrvstop | ATCGG**GAATTC**GACTACTCGTTACCGGTGGGCATCAGCT |

[1] Underlined and bold sequences indicate restriction sites.
